# The last mile problem in antibody design: benchmarking inverse folding and de novo generative models against computed binding free energies

**DOI:** 10.64898/2026.12.16.774716

**Authors:** Wanding Wang, Yucheng Cai, Jia Meng, Denis Bastieri, Daniel J. Rigden, Francesco Zonta

## Abstract

Generative AI methods for protein design have the potential to revolutionize drug discovery. However, they still face limitations because they generate antibodies based on the structural plausibility of the complex, and this does not ensure a high binding affinity. Here we propose a filtering strategy for generative AI methods based on MM/PBSA binding energies computed on a large number of configurations generated by molecular dynamics trajectories. We apply this strategy to five generative methods (ProteinMPNN, AbMPNN, AntiBMPNN, AntiFold and RFantibody) used to redesign an existing, very potent antibody (MG1131) against the immune checkpoint TIGIT. ProteinMPNN gave the most favourable binding energies, on average comparable to the starting antibody, while AbMPNN, AntiBMPNN and AntiFold performed similarly and RFantibody showed a much broader distribution. The internal scores of the generative models do not predict the MM/PBSA binding energy among their top-ranked candidates, so physics-based filtering provides information that the models’ own scores lack and can help prioritise candidates from large pools of generated sequences before experimental testing. Furthermore, our result suggest that inverse-folding methods may find sequences able to stabilize rare configurations with relatively lower binding energy, providing a concrete strategy to hunt for extremely potent antibodies.

## INTRODUCTION

The discovery of therapeutic antibodies has long relied on harnessing evolution, from immunization to phage display and combinatorial libraries, to select binders to a given target from large repertoires [1,2]. Computational methods have complemented these approaches, but have mostly been used to improve existing antibodies, because the sequence space is far too large to be sampled exhaustively in silico [3–5]. In recent years, this picture has begun to change. The success of AlphaFold in protein structure prediction [6,7] demonstrated that deep learning can predict protein structures from sequence with high accuracy, and opened the way to co-folding models for biomolecular complexes [8] and to generative AI methods [9]. As a result, *de novo* design of epitope-specific antibodies now appears achievable [10] and the ability to design antibodies that specifically bind to a desired target could revolutionize drug discovery in the near future [11].

Besides the aforementioned *de novo* protein structure generation methods [9,10], complementary inverse-folding (or structure to sequence) methods such as ProteinMPNN [12] have emerged. These methods propose amino acid sequences for a fixed backbone, seeking sequences predicted to fold into the given structure. Antibody-specific inverse-folding models such as AbMPNN, AntiBMPNN, and AntiFold extend this idea by training on antibody structures [13–15], although they differ in architecture (MPNN-based for AbMPNN and AntiBMPNN, a structure-conditioned transformer for AntiFold).

Compared with traditional discovery, which requires significant time and experimental resources [16], generative models can produce novel antibody sequences in hours and explore sequence space beyond what experimental libraries cover. These approaches, however, do not eliminate the need for an accurate evaluation of binding affinity. Generative models produce large candidate pools in a short time, but false positives, i.e. antibodies that bind poorly or not at all to the target, are the vast majority [17]. Therefore, to identify likely binders, filtering strategies need to be implemented [18]. AI-based affinity predictors [19] are beginning to address this need, but they have so far been validated on small-molecule ligands, and their antibody–antigen structure predictions remain behind AlphaFold3 [8,19]. Recent models report much higher hit rates, in antibodies [20] and in protein binders more generally [21]. These figures come from developer-run benchmarks and have not been independently validated.

This limitation may not be resolvable by better generative models alone. Most current models evaluate binding on a single, static configuration: they score the plausibility of one predicted bound pose rather than the ensemble of configurations the complex actually samples. Binding, however, is an ensemble property: affinity is determined by the free-energy difference between the bound and unbound ensembles, including entropic and solvation contributions, and not by the quality of any individual pose. Because this difference can fluctuate sharply with small changes in side-chain conformation and packing, a model that rewards a single plausible configuration is poorly matched to the quantity that decides whether an antibody binds. Interface confidence metrics such as ipTM and pAE measure the model’s confidence in the predicted placement of the chains, not the free energy of binding [7,8,22]. Furthermore, generative models may produce hallucinated structures that appear reasonable but are thermodynamically or biophysically unstable [17]. Closing this gap may require models that directly learn the probability distribution of the possible thermodynamic states [23,24].

Physics-based free energy estimates over conformational ensembles offer a practical route to rank candidates [25,26]. Here we propose to explicitly include binding free energy (*ΔG*) calculations to address “the last mile problem” in antibody design; that is, selecting which of the generated candidates are worth synthesizing. The underlying assumption is that antibodies with lower predicted binding energy in simulation will be more likely to bind to the target in experiments.

We compare two families of strategies: (i) *de novo* backbone generation (performed with RFantibody [10], followed by ProteinMPNN sequence design and RoseTTAFold2 filtering [27]), and (ii) inverse-folding sequence generation (designed on representative antibody–antigen conformations with ProteinMPNN, AbMPNN, AntiBMPNN and AntiFold [12–15]). We look for the design strategy which yields candidates with a better predicted *ΔG* and whether the scores produced by the models can serve as filters. Experimental validation of these predictions will be carried out in a follow-up work, as here we focus on evaluating filtering strategies.

Calculation of the binding affinity is performed with the MM/PBSA [28] method. While it has several known limitations, such as producing results with large fluctuations and ignoring explicit entropic contributions, it also brings several advantages. First, it has been reported to be more accurate than other faster computational methods [29–31], second its computational cost is relatively low compared with other rigorous methods, allowing the evaluation of hundreds of antibody–antigen pairs in weeks on a modern high computing cluster. Furthermore, in previous studies [4,32], we have shown that by taking averages of MM/PBSA evaluated *ΔG* over an ensemble of configurations extracted from ten short MD trajectory replicas we obtain a correlation with experimental results on a single target (Pearson correlation coefficient R=0.75 on a set of nine antibodies targeting CXCR2), whereas the Rosetta energy function [33], evaluated on the same trajectories, showed no correlation [32]. Finally, the proposed strategy for the calculation of the binding affinity, explicitly addresses the problem of the large fluctuations of predicted *ΔG*: each candidate is evaluated over ten independent replicas and their differences assessed against the replica-to-replica variability of the score, which we report as Z-scores.

The system chosen is the complex formed by the MG1131 antibody and TIGIT (T cell immunoreceptor with Ig and ITIM domains). TIGIT is an immune checkpoint receptor expressed on T cells and natural killer cells that contributes to immune evasion in cancer and has emerged as a key target in antibody drug research [34]. Given its well-defined binding interface and extensive structural data [35], this complex represents a suitable test system for our benchmark. In the following sections, we describe the evaluation protocol, compare the five design strategies on the TIGIT–MG1131 complex, and discuss the implications for antibody-design benchmarks.

## RESULTS

### Overview of the computational pipelines

We assessed five design methods in two families (Figure 1): four inverse-folding models (ProteinMPNN, AbMPNN, AntiBMPNN, AntiFold) and a *de novo* pipeline based on the antibody-specific configuration of RFdiffusion (RFantibody) [10,12–15]. Although the final results are compared on a common scale, the two families differ in important methodological ways, which are reflected in their pipelines. In the inverse-folding family, only the CDR-H3 loop of the heavy chain was redesigned, and the number of amino acid changes relative to the original MG1131 antibody was small (typically three to six per sequence and at most eight; Supplementary Figure 2). In the RFantibody pipeline, all six CDRs are generated, as the method is meant to produce a completely new antibody.

**Figure 1.**
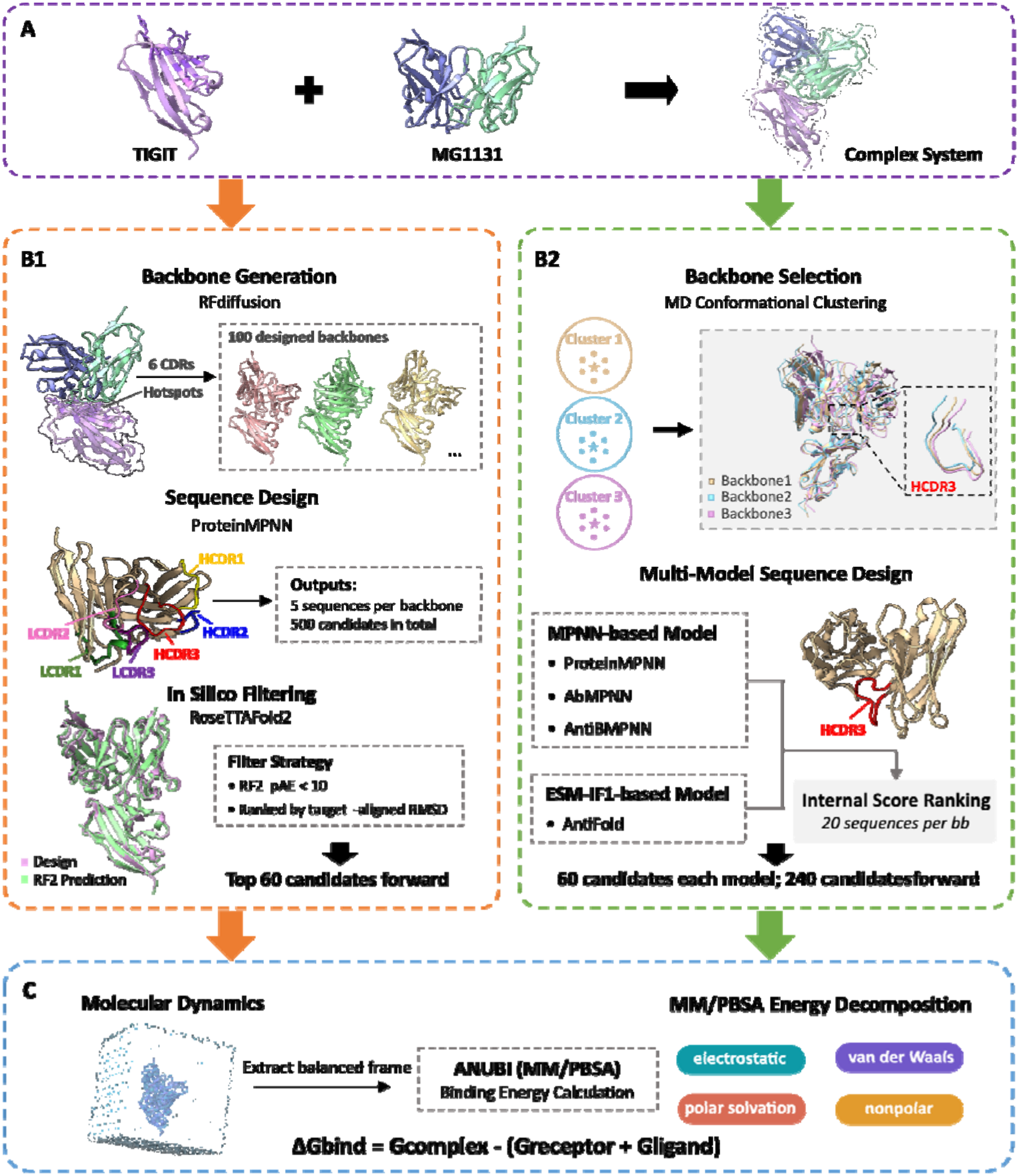
Computational Workflow of this work. **(A)** The TIGIT-MG1131 complex system serves as the input for both pipelines. **(B1)** RFdiffusion generates 100 antibody backbone structures targeting hotspots on TIGIT. ProteinMPNN subsequently designs the CDR sequences, generating five sequences per backbone and producing 500 candidate designs. The designed antibody–antigen complexes are then evaluated using RoseTTAFold2. Candidates are filtered based on predicted alignment error (pAE < 10) and ranked by target-aligned RMSD, with the top 60 designs selected for downstream analysis. **(B2)** Conformational clustering of MD trajectories is performed to identify three representative antibody backbone structures. These backbones are subsequently subjected to sequence design using four inverse-folding models, including three MPNN-based models (ProteinMPNN, AbMPNN, and AntiBMPNN) and one ESM-IF1-based model (AntiFold). Each model generates 20 sequences per backbone, producing 60 candidates per model, which are ranked using model-specific internal scores for candidate selection. **(C)** Selected candidates from both pipelines undergo MD pre-equilibration, followed by MM/PBSA-based binding free energy calculation using ANUBI to support final evaluation and analysis.

All five methods start from the atomic coordinates of the target antigen (TIGIT) and of the antibody MG1131, whose framework, the conserved scaffold of the variable domains that holds the CDR loops, is kept fixed (Figure 1 Panel A). The RFantibody pipeline, which we implemented as described in [10], first generates antibody backbones with a diffusion model conditioned on the target, designing the CDR loops and the placement of the antibody on TIGIT. Sequences for each backbone are then designed with ProteinMPNN, and all-atom coordinates are predicted with RoseTTAFold2. Candidates whose predicted structures fail the model’s own estimate criterion (predicted aligned error or pAE < 10 Å), are discarded, and the remaining candidates are ranked by the antibody RMSD after alignment on the target, to retain those most consistent with their designed backbones (Figure 1 Panel B1).

The inverse-folding methods, instead, require as input the structure of the antibody–antigen complex. This raises the question of how to choose a good starting configuration, because the crystal structure may slightly differ from the bound state under physiological conditions, when water and ions are present. To address this and to test how sensitive the methods are to the initial configuration, we sampled possible binding modes by running a 100 ns equilibrium MD simulation. The final 30 ns of this trajectory underwent a cluster analysis (with 0.15 nm cutoff) and three clusters emerged (encompassing respectively 90%, 7% and 3% of the trajectory). From each of these clusters, a representative frame (which we named respectively bb1, bb2 and bb3) was selected as starting point for the follow up analysis (Figure 1 Panel B2). Starting from the three backbone configurations, the different models generated a large pool (>30 000) of candidate sequences. The numbers of effectively different sequences varies between models, as sequences can be repeated in a generation pool. AbMPNN produces the largest final pool (9 000 to 17 000 per backbone), while AntiFold the smallest (about 200 sequence per each backbone).

**Table 1.**
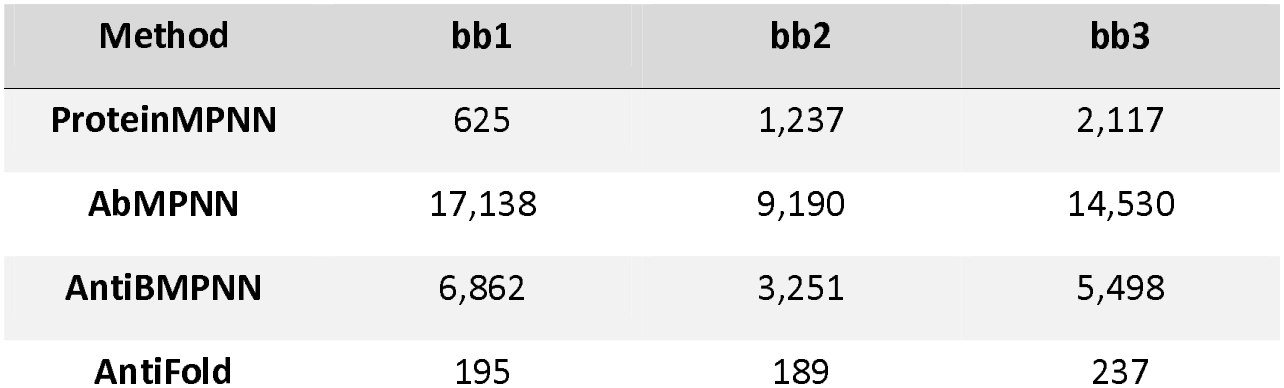
Number of unique sequences in each full design pool. AbMPNN and AntiBMPNN produce the most diverse pools, with up to 17,138 unique sequences (AbMPNN, bb1), while AntiFold is nearly deterministic, generating only 189–237 unique sequences per pool.

Top candidates from the five different methods (ranked by their respective internal score) entered the same MD-based evaluation: each model is first briefly equilibrated (see Methods), and the binding free energy of the antibody to TIGIT is then estimated with MM/PBSA as implemented in the ANUBI platform [5] (Figure 1C). In total, 300 antibody sequences were evaluated: 60 from the RFantibody pipeline and 240 from the inverse-folding models (4 methods × 20 sequences × 3 frames). After this filtering, two duplicated sequences were identified within AbMPNN’s set of 60 (bb1 and bb3; bb2 and bb3), and two sequences between AbMPNN and AntiFold, so 296 different sequences were finally tested. Their dendrogram (Supplementary Figure 1) does not reveal apparent sequences bias, as sequences generated by each methods do not cluster.

### Sequence Generation and Diversity

By construction, the inverse folding methods carry a small number of CDR-H3 substitutions (typically three to six per sequence, up to eight for AntiBMPNN, Supplementary Figure 2), because the framework and the remaining CDRs were held fixed. The average number of substitution to the original sequence is different between the various methods, as ProteinMPNN and AbMPNN are generally more conservative than AntiBMPNN and AntiFold. The difference comes from the default parameters of each method, and can be tweaked depending on the requirements.

Each *de novo* candidate, in contrast, resulted from redesign of all six CDRs. Therefore, sequence identity to the wild type spans a wide range, from 45% in the *de novo* pool (over the six CDRs) to around 90% in the backbone-fixed pools. We chose this approach because *de novo* design is intended to create new antibodies without additional input, while reverse folding methods are more suited to improve existing antibodies.

A detailed analysis of the substitutions introduced by each of the inverse folding methods (Figure 2) reveals some key difference in their functioning. While on average residues are conserved, due the limited the number of changes is limited by construction, it is evident that some positions (Arg99, Ser100, Ser102, Asp109 and Tyr110) are hotspots for modifications while the three Glycines (Gly101, Gly103 and Gly106) are barely touched by the algorithms. The average BLOSUM62 score [36] (Figure 3 panel A) shows that AbMPNN tends to introduce more conservative changes, while ProteinMPNN and AntiBMPNN have an almost neutral change overall, indicating a balance between conservative and radical changes. AntiFold, instead, has an overall negative BLOSUM62 score, indicating that it favors more radical substitutions. As for other chemical properties analysed, ProteinMPNN is very different from the other models, as it prefers smaller and more positive residues, while the other models prefers larger and more negative residues. Furthermore, ProteinMPNN prefers more hydrophilic residues, while AntiFold favors more hydrophobic residues and the other two models being more neutral. As a consequence, the net charge of the CDR-H3 loops is slightly positive for ProteinMPNN but slightly negative for the other three models.

**Figure 2.**
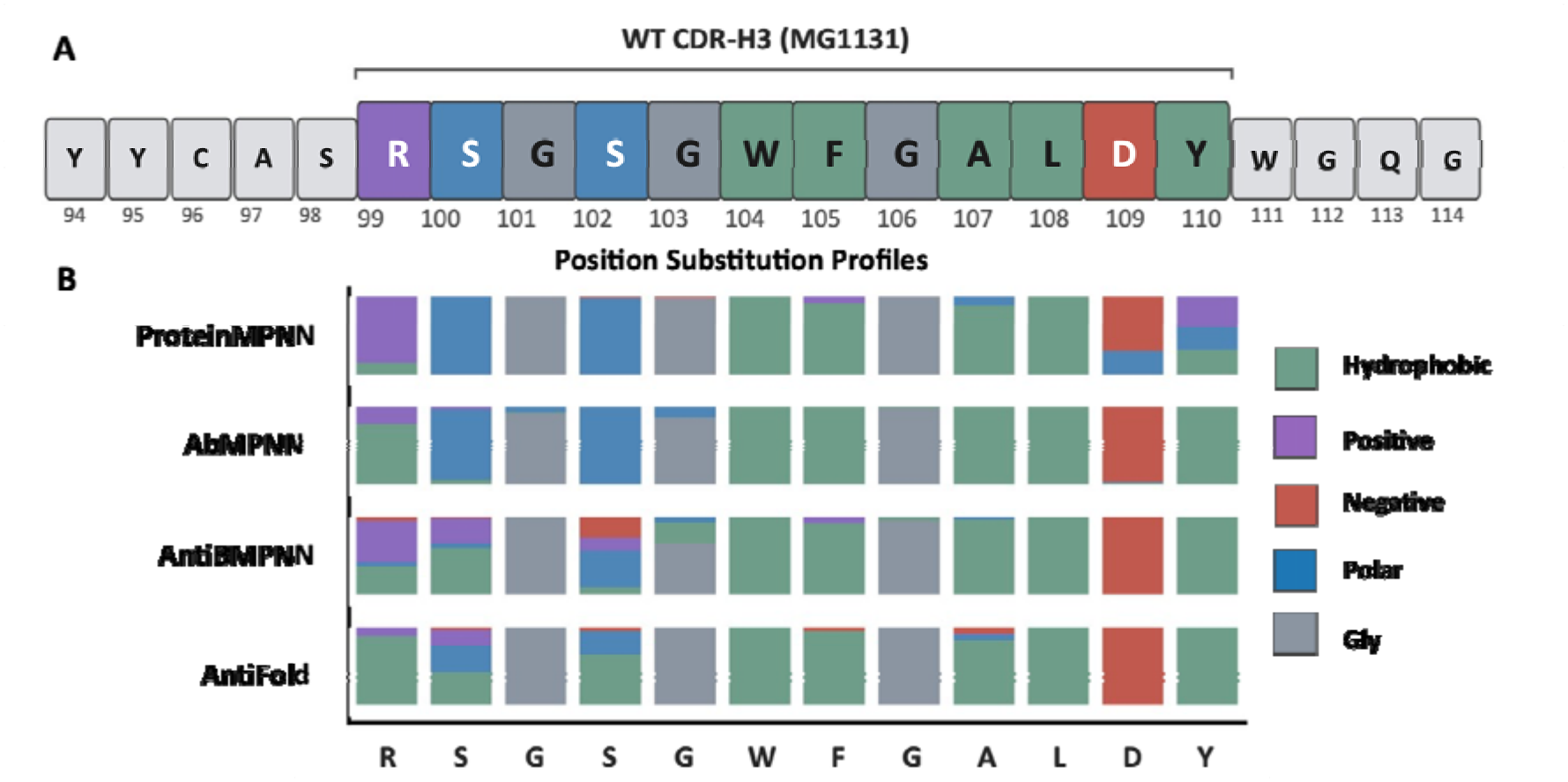
Wild-type CDR-H3 and the per-position substitution profiles of the four backbone-fixed models. **(A)** The wild-type CDR-H3 of MG1131 with its framework flanks, Kabat numbered (94-114) and residues colored by property: hydrophobic (Ala, Val, Ile, Leu, Met, Phe, Trp, Tyr) in green, polar (Ser, Thr, Asn, Gln) in blue, positively charged (Arg, Lys, His) in purple, negatively charged (Asp, Glu) in red. **(B)** Position substitution profiles of the retained top-20 candidates of each model, pooled across the three input backbones (n = 60), showing the amino-acid composition at each of the 12 CDR-H3 positions, with the wild-type residue indicated beneath each position.

**Figure 3.**
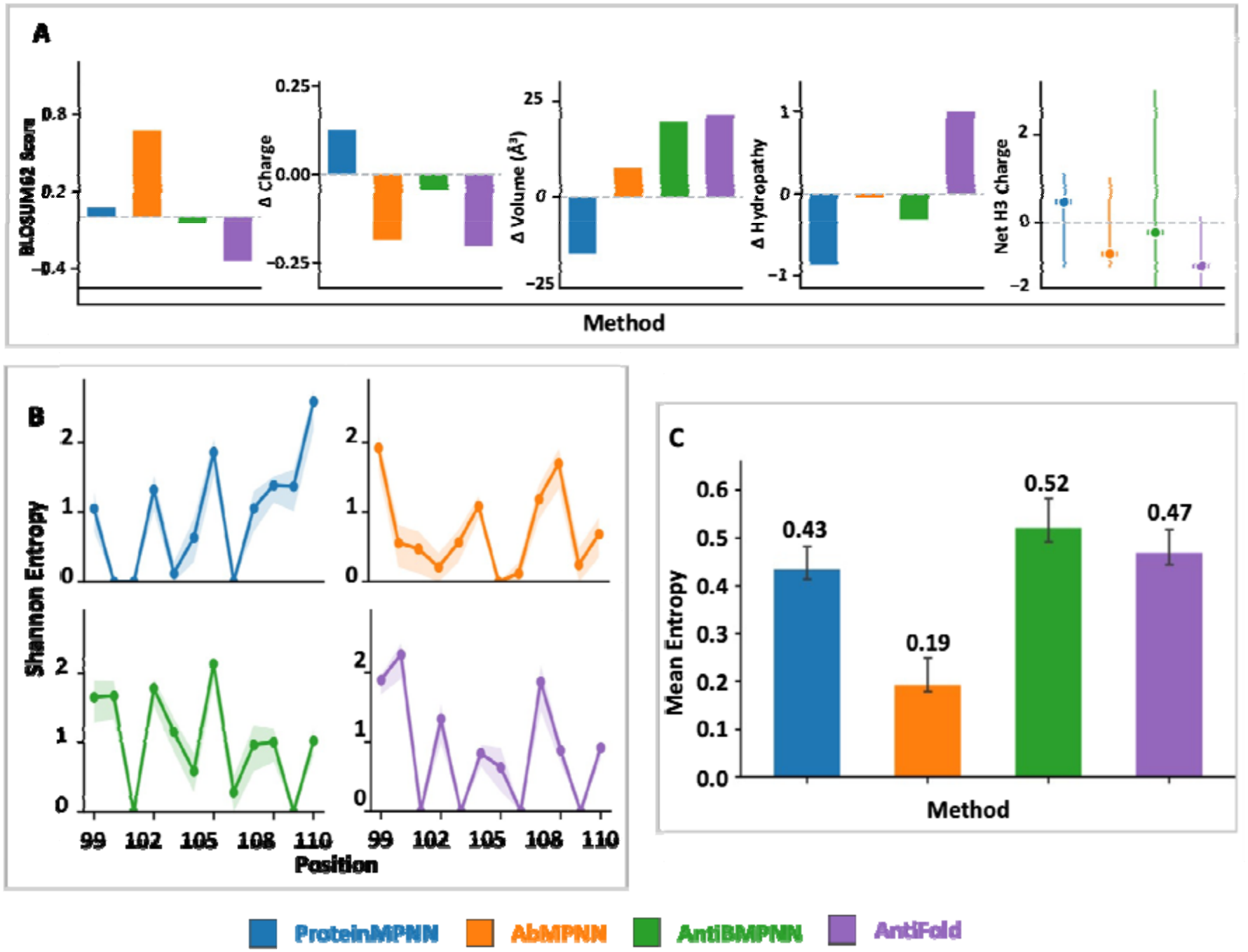
Substitution character, per-position entropy and cross-frame consistency of the retained designs. **(A)** Substitution character of the retained top-20 candidates of each backbone-fixed model, given as the mean BLOSUM62 score, the mean change in charge (R/K +1, D/E –1, H +0), the mean change in residue volume (Å3) and the mean change in hydropathy (Kyte-Doolittle) per substituted position, together with the net charge of the redesigned CDR-H3. **(B)** Per-position Shannon entropy of the retained candidates over the 12 CDR-H3 positions, one panel per model, with 95% bootstrap confidence bands. (C) Cross-frame consistency of the retained designs, given as the generalized Jensen-Shannon divergence of the three per-frame retained profiles.

Shannon entropy profiles of the substitutions (Figure 3 Panel B) confirms that changes to the original sequence are spread along the sequence, with the exception of the three Glycines mentioned above. To measure whether the methods effectively distinguish between the three different backbones used as starting sequences, we calculated the generalized Jensen-Shannon divergence (JSD) of the three profiles for each different method (Figure 3 panel C). The bars represent the entropy of the mixture of the three backbone profiles minus their mean entropy, so that higher values indicate a stronger dependence of the retained designs on the input backbone. ProteinMPNN, AntiMPNN and AntiFold are more sensitive to the choice of the frame (with a JSD between 0.43 and 0.52 bits) while AbMPNN produce more similar results (JSD = 0.19 bits).

An analogous sequence analysis for RFantibody (Figure 4 and Figure 5) shows that most changes are concentrated in the CDR-H3 and CDR-L3. The Shannon entropy per residue in these regions is consistently nearby 3 bits, while the inverse-folding methods reached maximum peaks of 2 bits. The chemical properties of the amino acid are also noticeably different from those obtained with by ProteinMPNN, despite RFantibodies sequences uses ProteinMPNN for the design (See Table 2). The mean BLOSUM62 score is –0.73, indicating profound differences with the wild type sequence of MG1131. Furthermore, the chosen amino acids tend to be more bulky (+7.7 Å³) and more hydrophobic than those obtained by ProteinMPNN directly, indicating that the redesign from RFantibody is significantly different from the MG1131, despite using the same scaffold.

**Figure 4.**
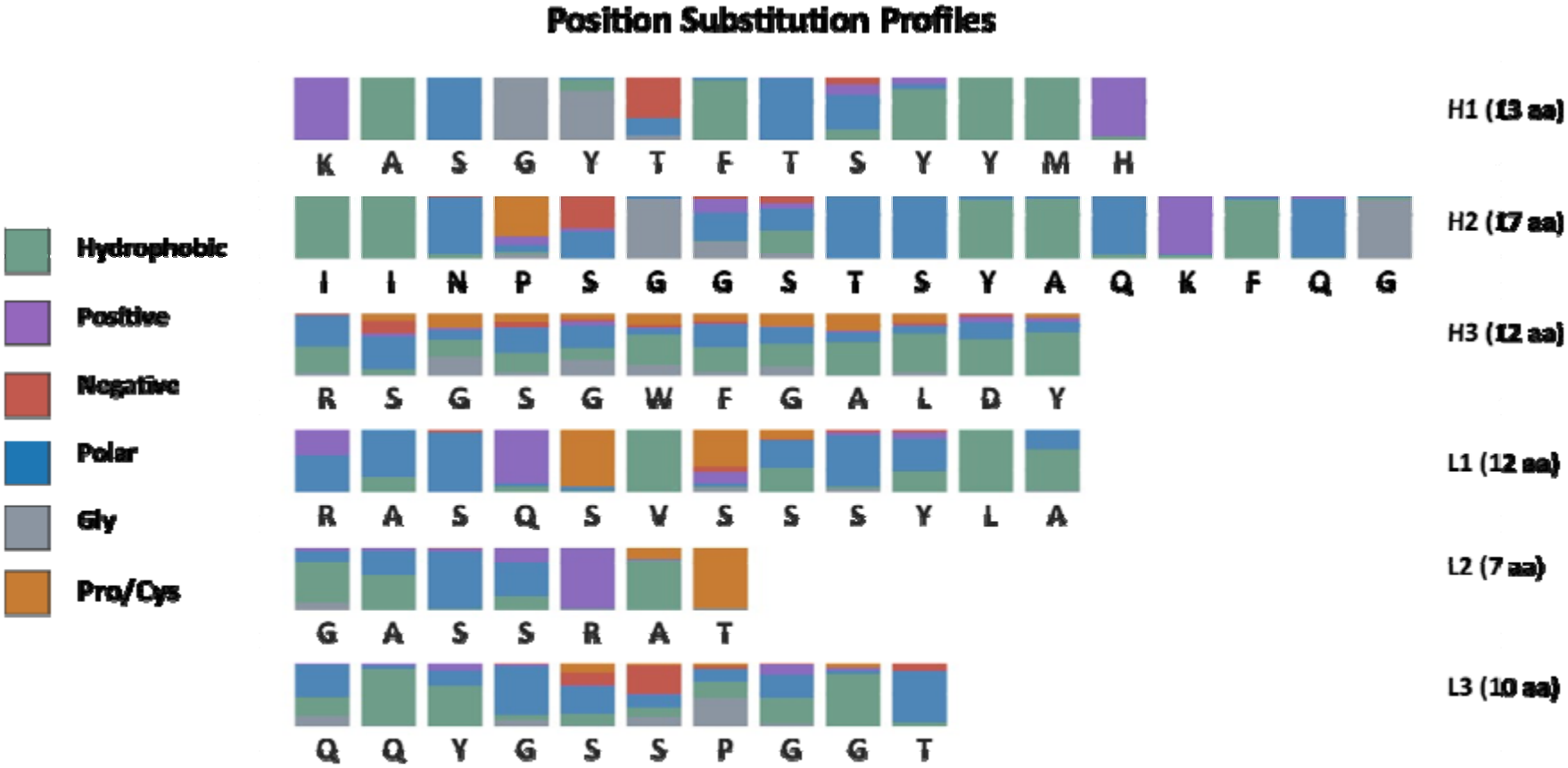
Per-position substitution profiles of the RFantibody designs. Position substitution profiles for each CDRs. For each CDR, the per-position amino acid profiles of the 60 designs at every wild-type aligned position, with the wild-type residue shown beneath each position and all position tiles aligned to a shared scale, so that substitution patterns can be compared across CDRs of different lengths. And residues colored by property: hydrophobic (Ala, Val, Ile, Leu, Met, Phe, Trp, Tyr) in green, polar (Ser, Thr, Asn, Gln) in blue, positively charged (Arg, Lys, His) in purple, negatively charged (Asp, Glu) in red, glycine in grey, and proline/cysteine in orange.

**Figure 5.**
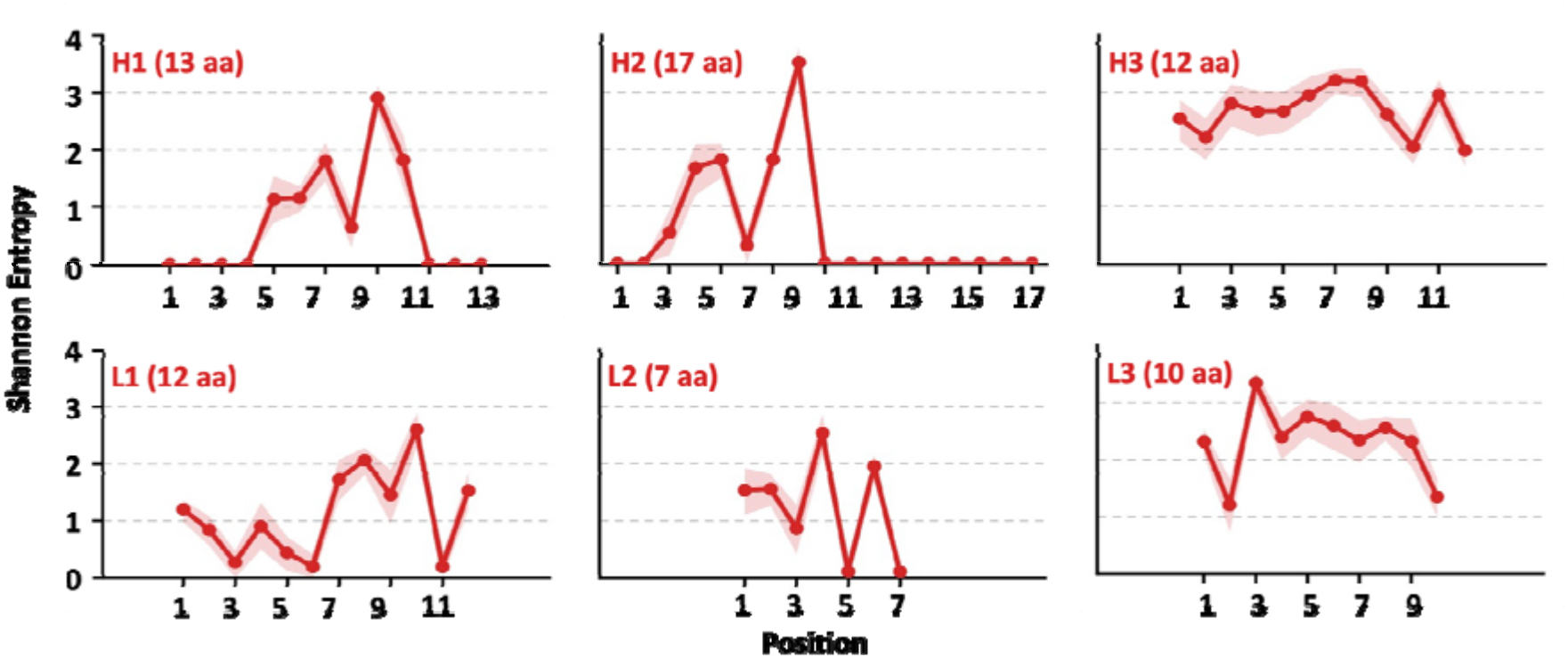
Per-CDR Shannon entropy of the RFantibody designs. Six panels, one per CDR (H1, H2, H3, L1, L2, L3), showing the Shannon entropy of the 60 designs at each wild-type aligned position with 95% bootstrap confidence bands. All panels share a common position scale and a common entropy scale (0-4 bits), and positions are numbered from the CDR N-terminus, ticked at every other position.

**Table 2.**
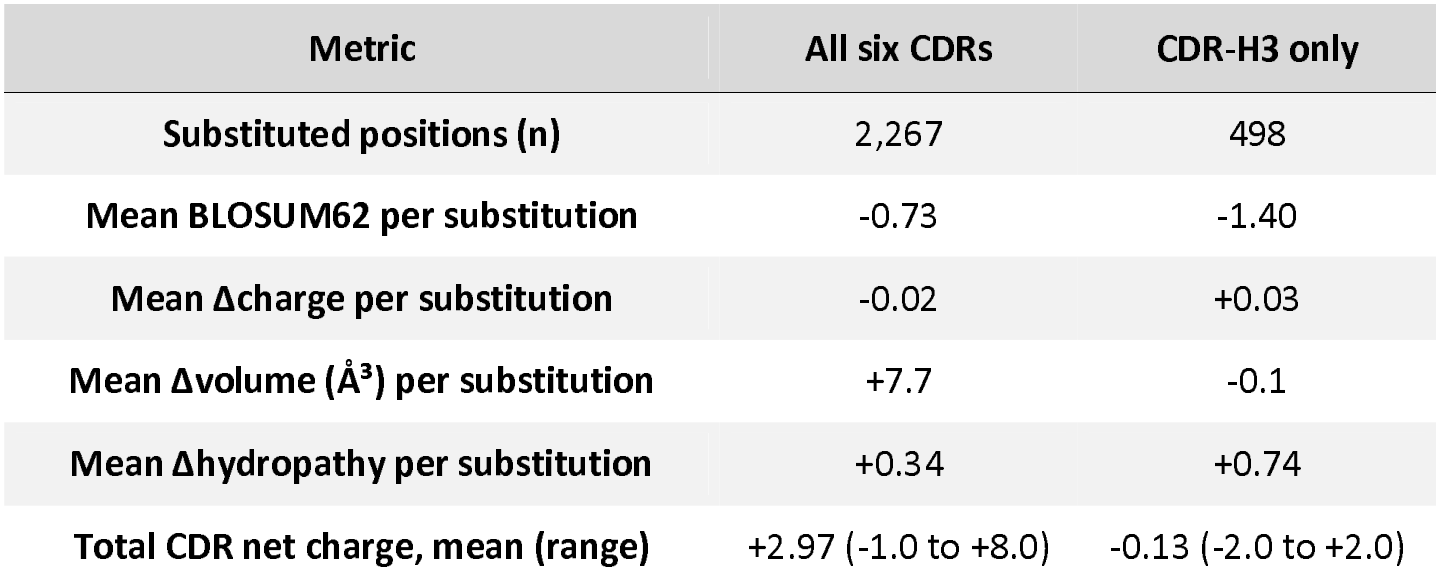
Substitution character of the RFantibody designs (n = 60), for all six CDRs and for CDR-H3 alone. Substitutions are counted only at wild-type-aligned positions (amino acids insertions or deletions are excluded from the count). Net charge is computed over the complete designed sequences and reported as mean (range); wild-type values are +4.0 for all six CDRs and 0.0 for CDR-H3.

| **Metric** | **All six CDRs** | **CDR-H3 only** |
|---|---|---|
| **Substituted positions (n)** | 2,267 | 498 |
| **Mean BLOSUM62 per substitution** | -0.73 | -1.40 |
| **Mean Δcharge per substitution** | -0.02 | +0.03 |
| **Mean Δvolume (Å<sup>3</sup>) per substitution** | +7.7 | -0.1 |
| **Mean Δhydropathy per substitution** | +0.34 | +0.74 |
| **Total CDR net charge, mean (range)** | +2.97 (-1.0 to +8.0) | -0.13 (-2.0 to +2.0) |

### Model Comparison by Binding Free Energy

The sequence analysis does not provide any hints of which of the proposed antibodies has potential to be a stronger binder to our target, or indeed a binder at all. Therefore we introduced a filter criterion based on evaluating the binding free energy of each antibody to the TIGIT molecule using molecular simulations.

As we have shown in our previous work [4,5,32], a good strategy is to average the binding free energy Δ*G* obtained with the MM/PBSA method [28] along a series of ten short MD trajectories (5 ns) starting from the same initial structure (Figure 6). In this way we obtain an ensemble average and we can mitigate one of the major limitation of the MM/PBSA method, i.e. the large variance of the results produced for configuration that shows very minor differences.

**Figure 6.**
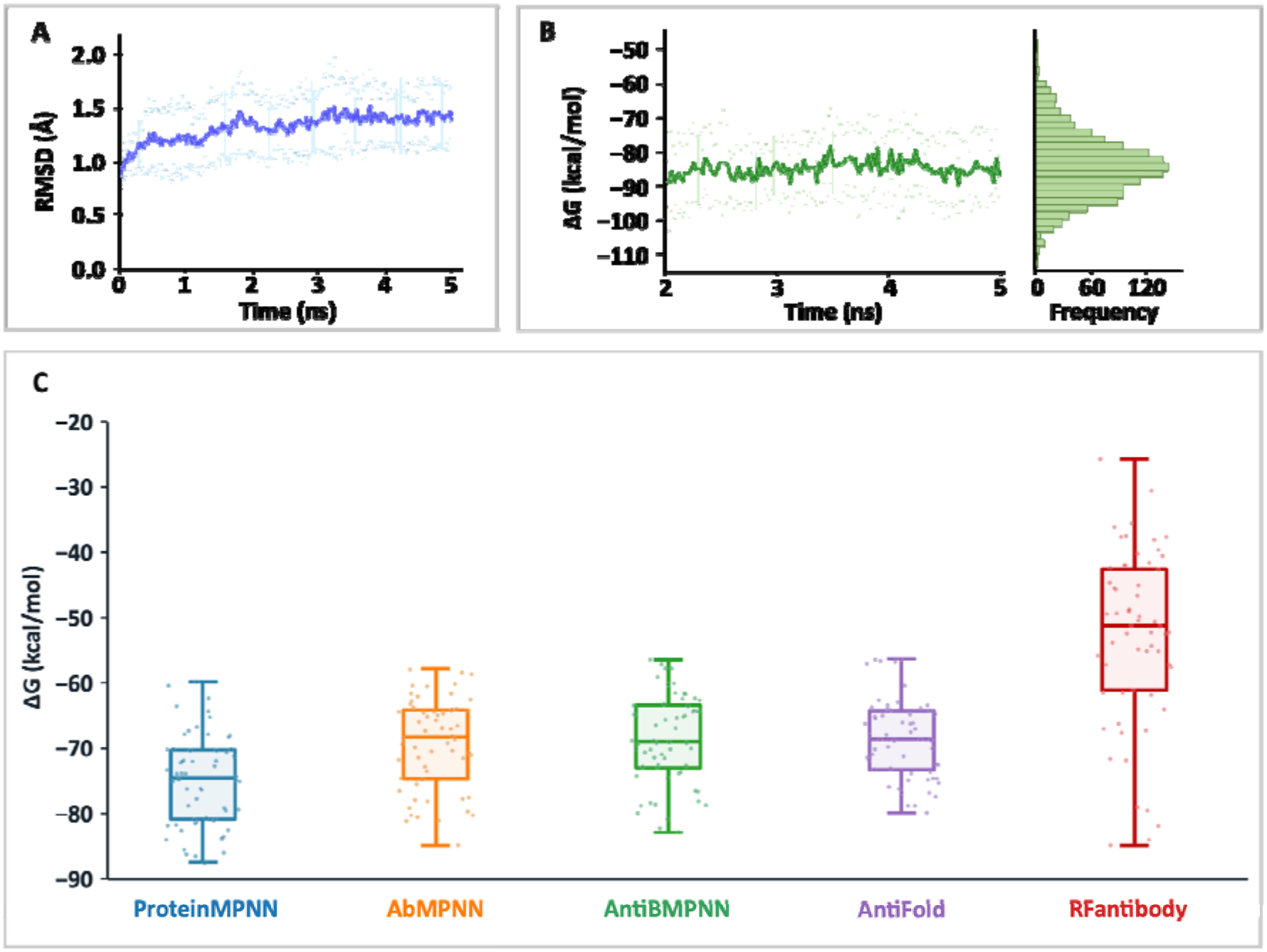
Statistical support for the method ranking. **(A)** Average and standard deviation of the RMSD during 10 independent 5 ns NPT production MD simulations for the candidate with the lowest ΔG among the RFantibody candidates (M58 –84.8kcal/mol). Using the equilibrium structure shared by the 10 independent production simulations as the reference, after PBC processing, an equally weighted least-squares rotation and translation fit is performed on the backbone atoms N, Cα, and C of the entire complex. **(B)** Average and standard deviation of binding energy calculated during the 10 different simulations. The horizontal histogram on the right shows the frequency distribution of per-frame binding energies. **(C)** Per-candidate binding ΔG distributions across five methods, with 60 candidates per method. Each point represents the mean MM/PBSA binding energy of per-candidate, while boxplots indicate the median, interquartile range (IQR), and whiskers extending to 1.5 times the IQR.

While calculations based on MM/PBSA do not correlate perfectly with experimental data, they can be reliable used as filtering strategy, in the sense that they distinguish very good binders from weaker binders [4,37], which is our final aim. By looking at the distribution of the Δ*G* for the 60 candidates antibodies obtained by each different method, we can assess their performance on our chosen target (Table 3). ProteinMPNN has the most favourable mean (−74.94 kcal/mol), followed by AbMPNN (−69.21), AntiBMPNN (−68.74) and AntiFold (−68.52). It also produced the best single candidate (−87.5 kcal/mol), ahead of AbMPNN and RFantibody (both −84.8), AntiBMPNN (−82.8) and AntiFold (−79.8). The RFantibody pool is on average about 22 kcal/mol less favourable than ProteinMPNN (−52.93 kcal/mol).

**Table 3.** Binding free energy statistics across the five generative methods. All binding free energy values are reported in kcal/mol. Mean and Median are the arithmetic mean and median of ΔG_bind_. Min. is the most favorable (most negative) value observed. Top 5 and Top 10 are the mean ΔG_bind_ values of the 5 and 10 most favorable candidates, respectively. The right-hand columns give the fraction of candidates with ΔG_bind_ at or below −70, −75 and −80 kcal/mol.

| **Backbone-fixed inverse folding (CDR-H3 only, 3 input backbones × 20 candidates)** |  |  |  |  |  |  |  |  |
| **Model** | **Mean ± SD** | **Median** | **Min.** | **Top 5** | **Top 10** | **≤ −70** | **≤ −75** | **≤ −80** |
|---|---|---|---|---|---|---|---|---|
| **ProteinMPNN** | -74.94 ± 6.97 | -74.55 | -87.5 | -86.34 | -84.81 | 80.0% | 46.7% | 30.0% |
| **AbMPNN** | -69.21 ± 6.88 | -68.25 | -84.8 | -81.52 | -80.25 | 41.7% | 23.3% | 10.0% |
| **AntiBMPNN** | -68.74 ± 6.81 | -69.05 | -82.8 | -80.90 | -79.48 | 45.0% | 18.3% | 5.0% |
| **AntiFold** | -68.52 ± 6.02 | -68.60 | -79.80 | -78.32 | -77.06 | 41.7% | 15.0% | 0.0% |
| **De novo generative design (all six CDRs redesigned, 60 ranked candidates)** |  |  |  |  |  |  |  |  |
| **Model** | **Mean ± SD** | **Median** | **Min.** | **Top 5** | **Top 10** | **≤ −70** | **≤ −75** | **≤ −80** |
| **RFantibody** | -52.93 ± 13.30 | -51.25 | -84.8 | -81.84 | -75.44 | 11.7% | 8.3% | 5.0% |

A Welch’s t-test (n = 60 per method, two-sided, degrees of freedom by the Welch-Satterthwaite approximation; Table 4 and Figure 6C) confirms that the difference is significant: ProteinMPNN lies 5.7 kcal/mol below AbMPNN (p = 1.4 × 10⁻⁵), 6.2 kcal/mol below AntiBMPNN (p = 2.7 × 10⁻⁶) and 6.4 kcal/mol below AntiFold (p = 3.6 × 10⁻⁷). The three specialized models are mutually indistinguishable (p = 0.56-0.85) and all four models lie significantly below RFantibody. Averaged over the three wild-type references (−74.67 kcal/mol; Figure 9B), ProteinMPNN is the only method whose designs match the starting antibody on average (−0.3 kcal/mol), while AbMPNN, AntiBMPNN, AntiFold and RFantibody fall short by 5.5, 5.9, 6.1 and 21.7 kcal/mol, respectively.

**Table 4.** Pairwise Welch t-tests of per-candidate ΔG_bind_ between the five generative methods. Each cell reports the mean difference in kcal/mol (row method minus column method) and the two-sided p value. Negative differences indicate stronger binding for the row method. The parameters n = 60 candidates per method, and df follows the Welch-Satterthwaite approximation. (*** means p < 0.001; n.s. means not significant.)

|  | **AbMPNN** | **AntiBMPNN** | **AntiFold** | **RFantibody** |
|---|---|---|---|---|
| **ProteinMPNN** | -5.7 (1.4x10<sup>-5</sup>) *** | -6.2 (2.7x10<sup>-6</sup>) *** | -6.4 (3.6x10<sup>-7</sup>) *** | -22.0 (5.2x10<sup>-19</sup>) *** |
| **AbMPNN** | - | -0.5 (0.71) n.s. | -0.7 (0.56) n.s. | -16.3 (6.1x10<sup>-13</sup>) *** |
| **AntiBMPNN** | - | - | -0.2 (0.85) n.s. | -15.8 (1.8x10<sup>-12</sup>) *** |
| **AntiFold** | - | - | - | -15.6 (2x10<sup>-12</sup>) *** |

The mean Δ*G* for the top ten and top five candidates preserves this ranking for the four backbone-fixed methods; RFantibody ranks second on the top five but last on the top ten (−75.44 kcal/mol). The number of ProteinMPNN candidates at or below −70 kcal/mol (80.0%) is roughly twice that of AbMPNN (41.7%), AntiBMPNN (45.0%), or AntiFold (41.7%). The results from RFantibody have a very large variance. Despite having the worst average, the bottom tail of its distribution is competitive with the other methods. Its best candidate ties with AbMPNN at −84.8 kcal/mol, the Top 5 mean (−81.84 kcal/mol) rank second among the methods, and 11.7% of its candidates reach −70 kcal/mol.

The ranking of the best designs is robust to resampling of the candidate pools (Figure 7). Because the Top-5 mean is an order statistic with no closed-form standard error, we estimated its uncertainty by bootstrap, re-selecting the five best candidates in each resample (Methods). ProteinMPNN has the most favourable Top-5 mean (−86.3 kcal/mol, 95% CI [−87.1, −84.1]), and its interval does not overlap those of AbMPNN (−81.5), AntiBMPNN (−80.9) or AntiFold (−78.3), which form a second tier (Figure 7B). RFantibody has a Top-5 mean (−81.8) similar to the second tier, but by far the widest interval ([−84.5, −72.4]). This reflects its broad candidate distribution, in which a few very favourable designs coexist with a poor average (Figure 7A), and it makes its rank the least certain. The Top-5 advantage of ProteinMPNN is 4.8 kcal/mol over AbMPNN (95% CI [2.3, 6.6]), 5.4 over AntiBMPNN ([3.1, 7.3]), 8.0 over AntiFold ([5.5, 10.0]) and 4.5 over RFantibody ([1.0, 13.9]) (Figure 7C). None of these intervals includes zero, so the lead of ProteinMPNN is not driven by a few exceptional candidates. This analysis addresses the sampling of candidates only. It says nothing about the accuracy of the MM/PBSA scores or the choice of input backbones.

**Figure 7.**
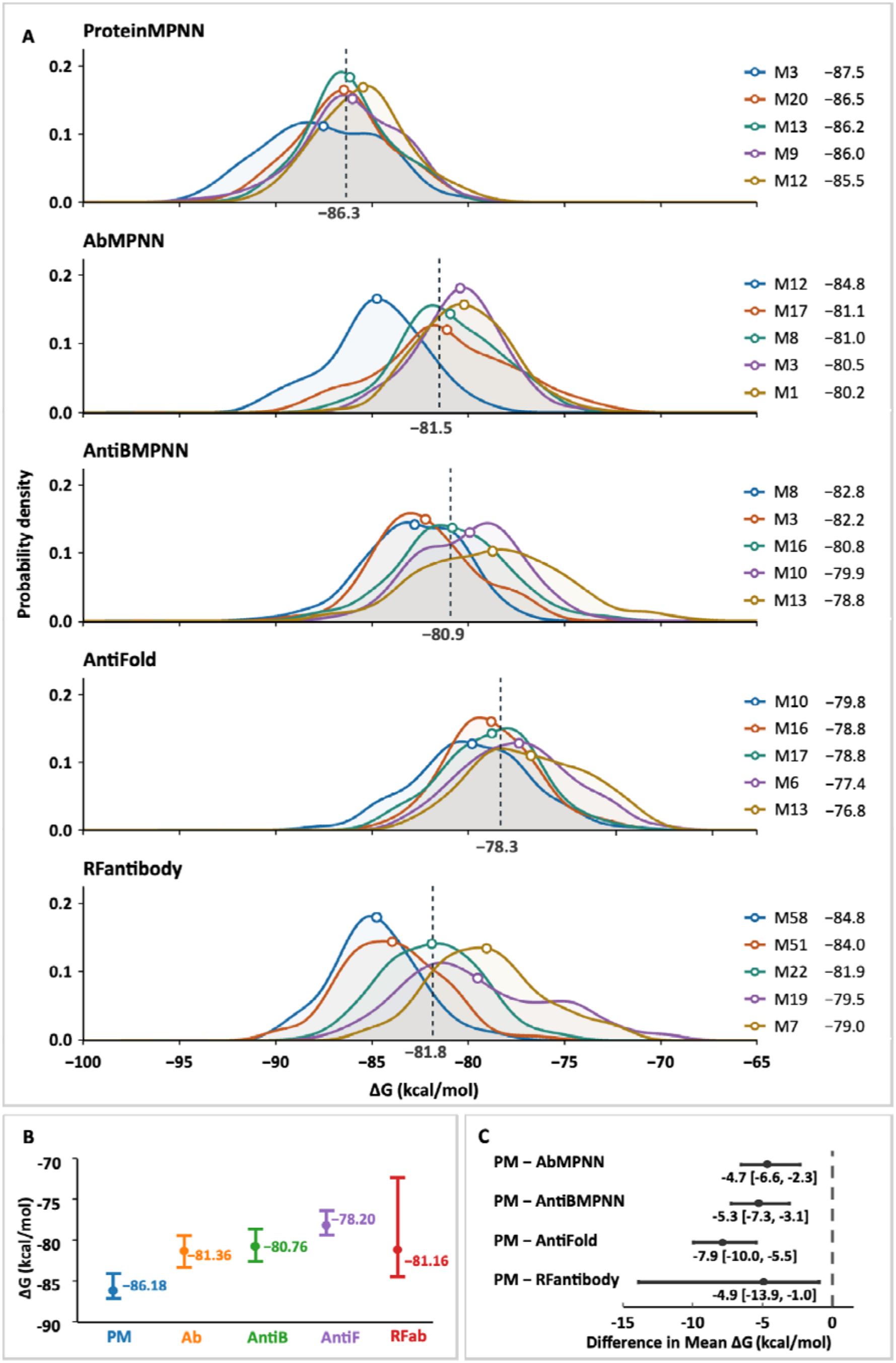
Distributions of binding free energies for the five generative methods. **(A)** Probability density of binding ΔG for the 60 evaluated candidates of each method (kcal/mol); the five most favorable candidates of each method are marked and listed, and the dashed line marks their mean (top-5 mean). The four backbone-fixed methods cluster around −69 to −75 kcal/mol, whereas RFantibody is broader and shifted toward less favorable values but has a comparable best tail. (B) Top-5 mean ΔG per method (ProteinMPNN [PM], AbMPNN [Ab], AntiBMPNN [AntiB], AntiFold [AntiF], RFantibody [RFab]), with 95% bootstrap confidence intervals (10,000 resamples of the candidate pool), with the top 5 re-selected in each iteration. Points show bootstrap medians, which differ by 0.1–0.7 kcal/mol from the observed Top-5 means of panel A and Table 3, because the Top-5 mean is an extreme-order statistic and its bootstrap distribution is shifted toward less favourable values. **(C)** Top-5 mean difference between ProteinMPNN and each other method (ProteinMPNN minus the compared method), with bootstrap 95% CIs; the dashed line marks no difference. Points show bootstrap medians of the difference (observed differences: −4.8, −5.4, −8.0 and −4.5 kcal/mol). An interval excluding zero indicates that the ranking difference is robust to resampling.

In Figure 8 we compare the internal evaluation metrics of each method with the calculated ΔΔG. For ProteinMPNN, the score (mean negative log-likelihood of the designed positions; lower values indicate higher model confidence) has a pooled Spearman correlation of ρ = −0.65 with ΔΔG across the 60 candidates. This is the only sizeable correlation among the five methods. Its sign is opposite to that of a useful predictor, which would pair lower scores with more favourable ΔΔG, and it is explained by the grouping of candidates by backbone: bb3 designs have both the highest scores (about 1.03–1.07, against 0.76–0.91 for bb1 and bb2) and the most favourable ΔΔG (Figure 8A). Computed separately on the 20 candidates of each backbone, the coefficients are −0.27 (bb1), +0.42 (bb2) and −0.13 (bb3), none of them significant (Supplementary Table 1). For the other three backbone-fixed methods the within-backbone coefficients are equally small and non-significant (AbMPNN: bb1 −0.08, bb2 −0.19, bb3 +0.24; AntiBMPNN: bb1 −0.18, bb2 +0.05, bb3 −0.14; AntiFold: bb1 +0.19, bb2 +0.12, bb3 −0.07; Supplementary Table 1), with no consistent sign across backbones. The score therefore does not rank sequences by binding energy within a backbone. Because these correlations are computed on the top 20 candidates retained by the internal score itself (about 1–3% of the unique sequences for ProteinMPNN, 0.1–0.2% for AbMPNN, 0.3–0.6% for AntiBMPNN and 8–11% for AntiFold), the range of the score is truncated and any correlation is attenuated, so a weak relationship over the whole pool cannot be excluded. Among the retained candidates, however, the internal score does not predict binding.

**Figure 8.**
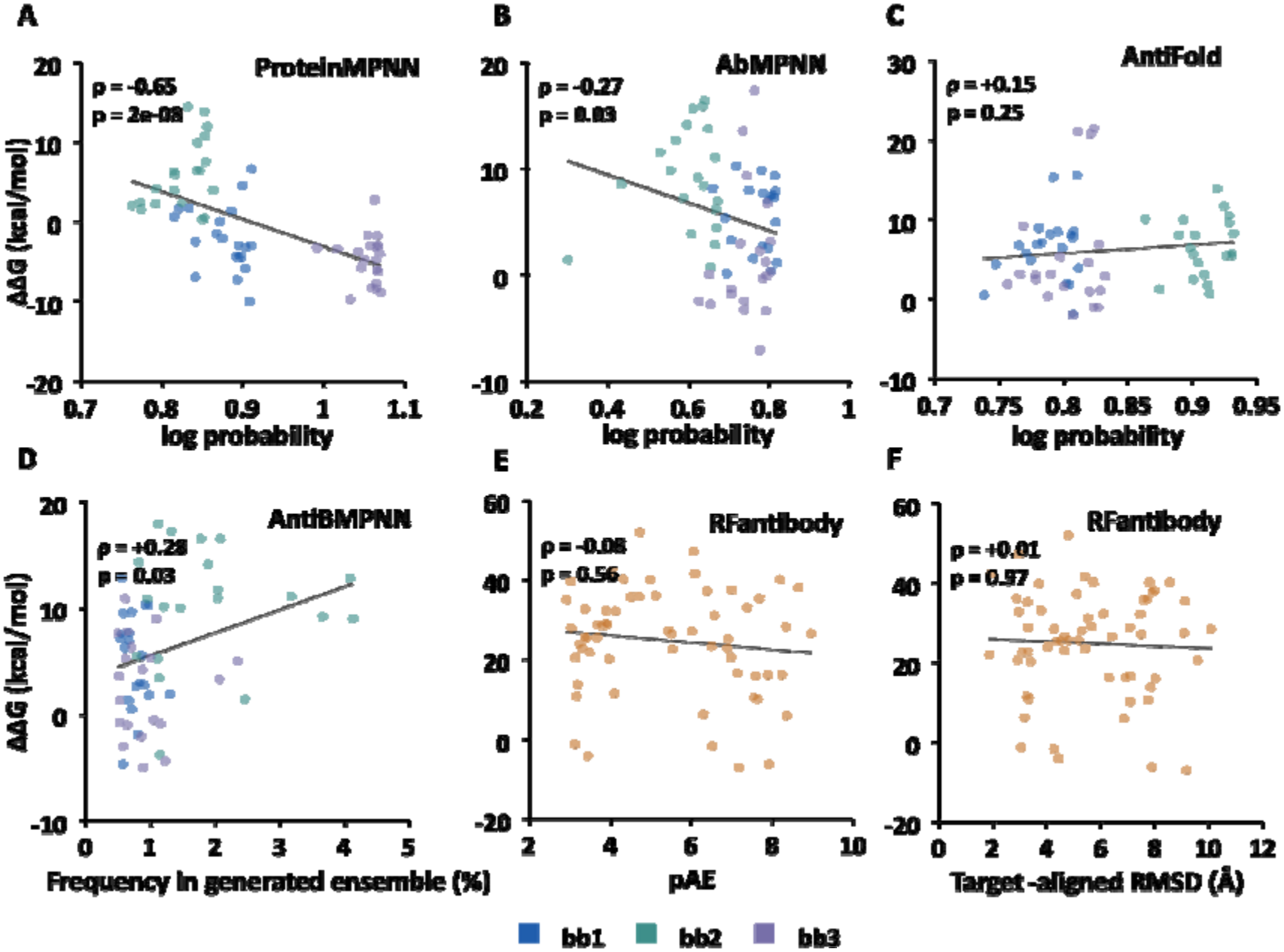
Internal scores versus MM/PBSA estimates of for the five methods. Spearman correlation coefficients are computed across the 60 candidates of each method. Points are colored by backbone frame. The x-axis shows each model’s own score: mean negative log-likelihood for ProteinMPNN, AbMPNN and AntiFold, occurrence frequency for AntiBMPNN, and pAE or target-aligned RMSD for RFantibody.

### Backbone Dependence of Model Performance

The selection of the initial backbone configuration appears to be important to produce sequences with high binding affinity since the distribution of the binding energies significantly depends on the chosen configuration. The three different configuration emerged from a clustering analysis with a cutoff of 1.5 A, and the difference between the three frames is difficult to ascertain by visual inspection. (Figure 9 Panel A). Calculation of the binding free energy of the wild type based on the ANUBI protocol for the three backbones led to −71.9 ± 10.9, −74.3 ± 5.6, and −77.8 ± 9.7 kcal/mol for bb1, bb2, and bb3, respectively, none of the differences being significant, due to the large variance of the energy calculation with MM/PBSA. Nevertheless, the new candidates obtained from bb1, the largest cluster (90% of frames), were slightly more favourable than those from bb2 (−1.8 kcal/mol; p = 0.029 uncorrected, not significant after Bonferroni correction for three comparisons; Table 5). The top five candidates of each of the four inverse-folding methods all originated from bb3, the smallest cluster (3 of 100 frames; Table 6). One possible explanation is that inverse-folding methods can identify sequences that stabilize CDR-H3 conformations rarely visited by the wild-type antibody. Since the wild type also scores best on this backbone and only one frame per cluster was tested, a frame-specific effect cannot be excluded; this hypothesis will be tested in a follow-up study.

**Figure 9.**
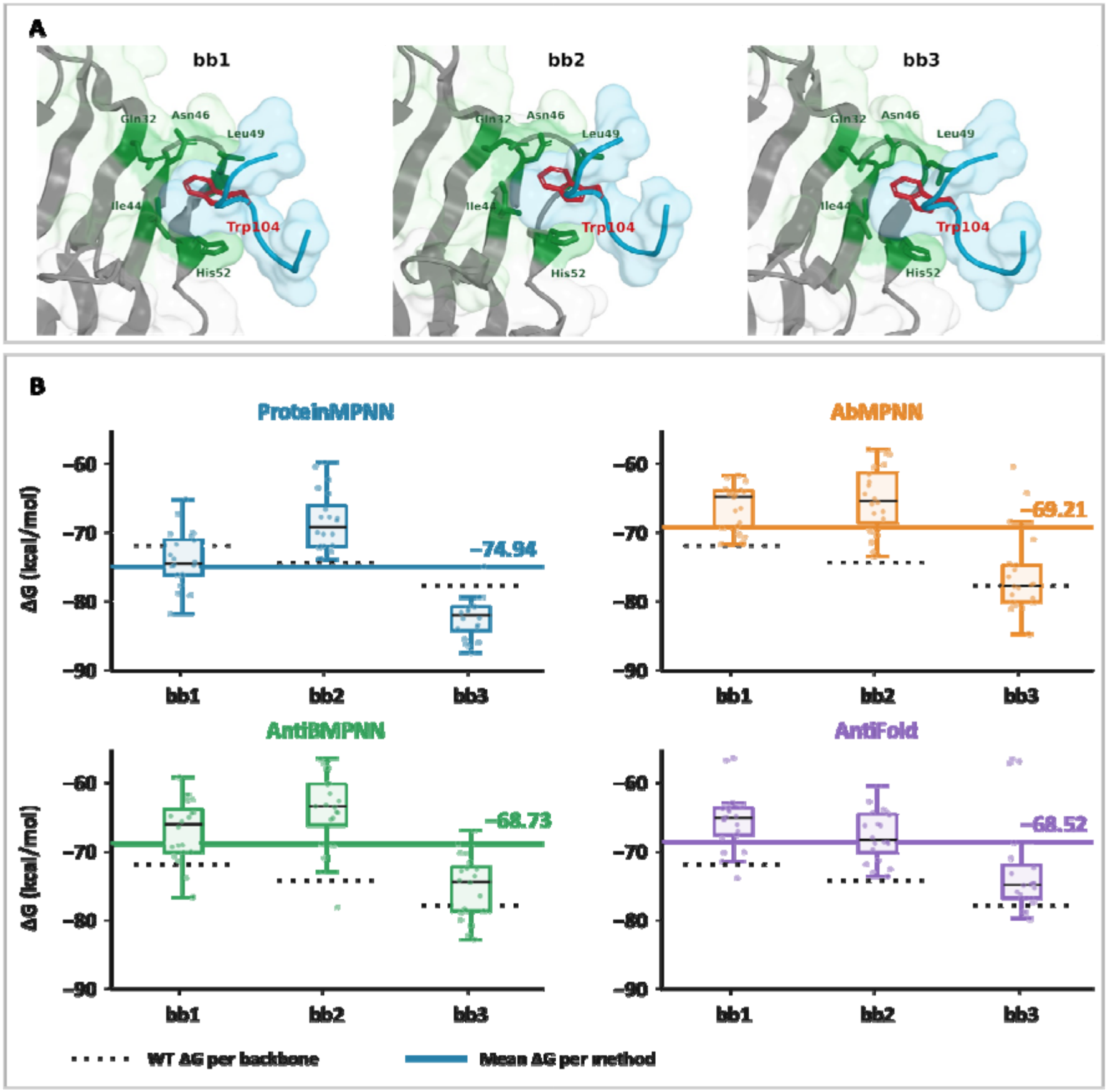
Binding energies and CDR-H3 substitution frequencies of each method. **(A)** Binding pocket in the TIGIT across three backbone models. The antibody heavy-chain loop is shown in blue, the Trp104 (a key paratope residue, with its side chain deeply inserted into a pocket formed by five hTIGIT epitope residues: Gln32, Ile44, Leu49, Asn46, and His52) side chain in red, and the TIGIT pocket residues in green. Transparent surfaces outline the binding interface. Residues are numbered according to the real models. **(B)** Backbone-fixed candidates are grouped by input backbone frame (bb1–bb3), with the per-frame wild-type references shown as dotted lines (−71.9, −74.3, and −77.8 kcal/mol for bb1, bb2, and bb3, respectively). Points represent individual candidates, while boxplots indicate the median, interquartile range (IQR), and whiskers extending to 1.5 times the IQR.

**Table 5.**
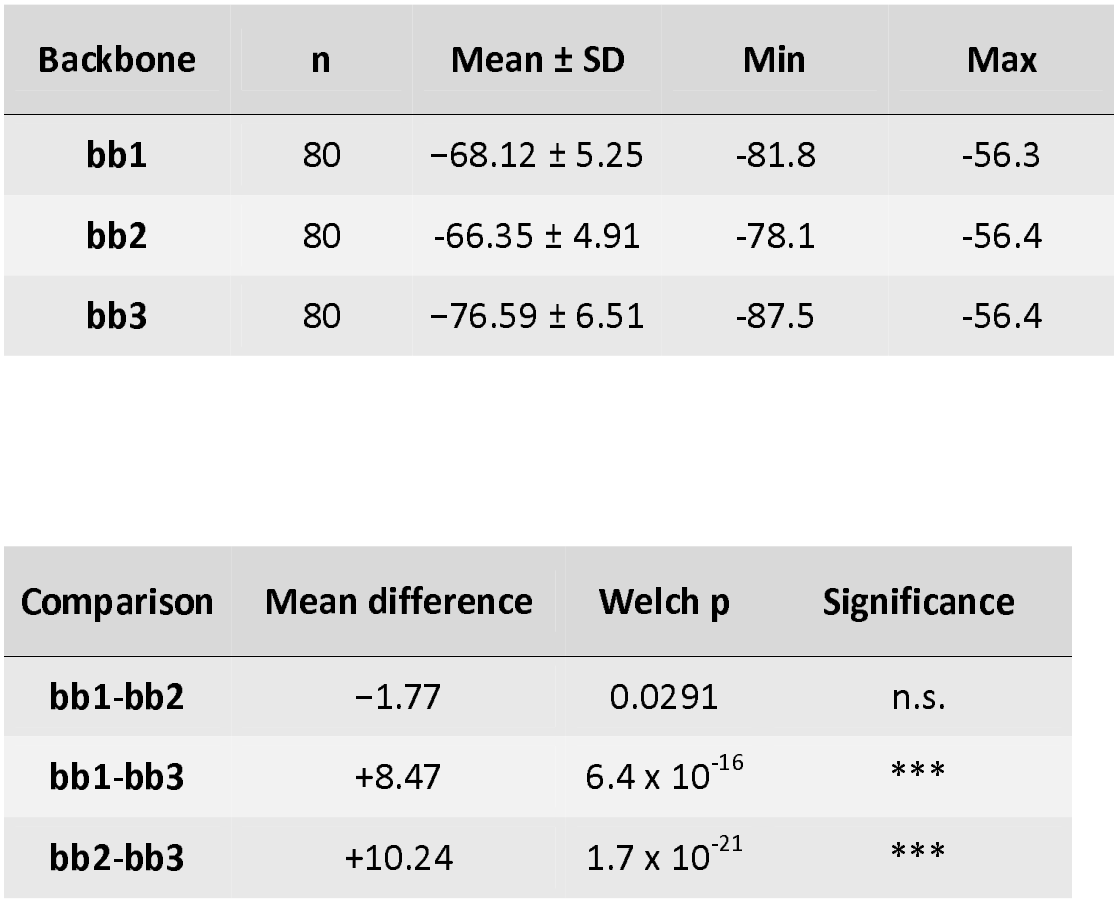
ΔG of backbone-fixed designs by input backbone (kcal/mol). The upper block pools the candidates of the four backbone-fixed models for each backbone (n = 80, i.e. 20 per model) and reports the mean and standard deviation across candidates, together with the most and least favourable values. The lower block gives the pairwise mean differences, where a negative value favours the first backbone, with uncorrected two-sided Welch p values. Configuration bb3 gives significantly stronger designs than both bb1 and bb2, while the bb1–bb2 difference is small and not significant after Bonferroni correction for the three comparisons (p = 0.029 uncorrected)

| **Backbone** | **n** | **Mean ± SD** | **Min** | **Max** |
|---|---|---|---|---|
| **bb1** | 80 | −68.12 ± 5.25 | -81.8 | -56.3 |
| **bb2** | 80 | -66.35 ± 4.91 | -78.1 | -56.4 |
| **bb3** | 80 | −76.59 ± 6.51 | -87.5 | -56.4 |
| **Comparison** | **Mean difference** | **Welch p** | **Significance** |  |
| **bb1-bb2** | −1.77 | 0.0291 | n.s. |  |
| **bb1-bb3** | +8.47 | 6.4 x 10<sup>-16</sup> | *** |  |
| **bb2-bb3** | +10.24 | 1.7 x 10<sup>-21</sup> | *** |  |

**Table 6.** Top five candidates of five generative method, ranked by binding free energy. ΔG values are in kcal/mol and are reported as mean ± standard deviation over ten independent replicas. Top five candidates of Backbone-based inverse folding models. All four of their top candidates come from backbone bb3.

| **Method** | **Candidate** | **Binding Energy (kcal/mol)** | **Backbone** |
|---|---|---|---|
| **ProteinMPNN** | M3 | -87.5 ± 5.0 | bb3 |
|  | M20 | -86.5± 4.4 | bb3 |
|  | M13 | -86.2± 4.0 | bb3 |
|  | M9 | -86.0± 6.7 | bb3 |
|  | M12 | -85.5± 4.0 | bb3 |
| **AbMPNN** | M12 | -84.8± 4.8 | bb3 |
|  | M17 | -81.1± 5.0 | bb3 |
|  | M8 | -81.0± 5.8 | bb3 |
|  | M3 | -80.5± 6.4 | bb3 |
|  | M1 | -80.2± 3.7 | bb3 |
| **AntiBMPNN** | M8 | -82.8± 4.7 | bb3 |
|  | M3 | -82.2± 4.3 | bb3 |
| **Method** | **Candidate** | **Binding Energy (kcal/mol)** | **Backbone** |
|  | M16 | -80.8± 4.6 | bb3 |
|  | M10 | -79.9± 9.7 | bb3 |
|  | M13 | -78.8± 6.9 | bb3 |
| **AntiFold** | M10 | -79.8± 5.5 | bb3 |
|  | M16 | -78.8± 7.7 | bb3 |
|  | M17 | -78.8± 3.9 | bb3 |
|  | M6 | -77.4± 8.2 | bb3 |
|  | M13 | -76.8± 7.8 | bb3 |
| **RFantibody** | M58 | -84 .8± 6.6 |  |
|  | M51 | -84.0± 3.7 |  |
|  | M22 | -81.9± 2.5 |  |
|  | M19 | -79.5± 7.8 |  |
|  | M7 | -79.0± 11.9 |  |

### Are newly designed antibodies better than the original WT?

An important question that needs to be addressed is whether these methods can be used to identify candidates for experimental follow-up. This is a difficult task because, on one hand, we need to produce an accurate sampling of the configuration space and, on the other hand, the MM/PBSA method is highly sensitive to minor configuration changes and produces results with an unrealistically large variance. We therefore compared each candidate with the wild-type reference of its backbone by a one-sided Welch t-test on the ten per-replica ΔG values, counting candidates as significantly better at p < 0.05 and p < 0.025 (Methods; Table 7). Taken as a simple count, the number of candidates crossing these thresholds does not exceed what 300 tests would produce by chance (10 observed against 15 expected at p < 0.05, and 6 against 7.5 at p < 0.025; Table 7), so the count alone carries little weight. The candidates that do cross the stricter threshold, however, are far from scattered: all six are ProteinMPNN designs, five of them generated on bb3. Under a null model in which significant candidates are distributed uniformly across the thirteen method-backbone groups, the probability that at least five of six fall in a single group is about 2 × 10⁻⁴. Since all comparisons within one backbone share a single wild-type reference, the tests are not fully independent and this probability is approximate; we also note that the wild type references carry standard errors of about 3 kcal/mol on bb3, a substantial fraction of the margins of the improvements (−7.7 to −9.9 kcal/mol). The concentration of the improvements in one method on one backbone is nonetheless unlikely to be a chance artefact.

**Table 7.** Number of candidate antibodies significantly more favourable than the wild type, counted per input backbone. Each candidate is compared with the wild-type reference of its backbone by a one-sided Welch t-test on the ten per-replica ΔG values, with Welch–Satterthwaite degrees of freedom (9–18), and is counted when its p value falls below 0.05 or 0.025 (the latter equivalent to p < 0.05 two-sided). N is 20 candidates per backbone for the backbone-fixed methods and 60 for RFantibody. The observed counts do not exceed the chance expectation of 300 tests, and the tests are not fully independent because candidates within a backbone share one wild type reference; the evidence for genuine improvement comes instead from the clustering of the hits, as described in the text.

| **Backbone-fixed inverse folding (CDR-H3 only, 3 input backbones × 20 candidates)** |  |  |  |
| **Method** | **Backbone** | **p < 0.05** | **p** < 0.025 |
|---|---|---|---|
| **ProteinMPNN** | bb1 | 1 | 1 |
|  | bb2 | 0 | 0 |
|  | bb3 | 6 | 5 |
| **AbMPNN** | bb1 | 0 | 0 |
|  | bb2 | 0 | 0 |
|  | bb3 | 1 | 0 |
| **AntiBMPNN** | bb1-bb3 | 0 | 0 |
| **AntiFold** | bb1-bb3 | 0 | 0 |
| **De novo generative design (all six CDRs redesigned, 60 ranked candidates)** |  |  |  |
| **Method** | **Backbone** | **p** < 0.05 | **p** < 0.025 |
| **RFantibody** | de novo | 2 | 0 |
| **Observed and expected numbers of candidates significantly better than the wild type** |  |  |  |
| **Threshold** | **Expected if no design were better** | **Observed** |  |
| **P < 0.05** | 15 | 10 |  |
| **P < 0.025** | 7.5 | 6 |  |

The results confirm the overall performance of the various methods: ProteinMPNN provides the better antibodies, and bb3 is the best starting point for the inverse-folding methods, while AntiFold shows the weakest performance, as none of its antibodies are predicted to be significantly better than the wild type.

## DISCUSSION

Generative AI methods have recently emerged as powerful tools for antibody and protein design and now reliably produce positive results in little time. However, they still face a major limitation due to the relatively high number of negative results, i.e. predictions that do not lead to the desired biochemical properties. This appears to be an intrinsic issue, as most of the methods rely on compatibility of a proposed sequence with a structure, but do not take in consideration the dynamical properties of the system.

In this article we explore the performance of five different generative methods (four inverse folding and one *de novo* design methods) in their ability to effectively design antibodies against a common target (the TIGIT immune checkpoint). All the methods are compared with the same metric, i.e. the (predicted) binding free energy of the antibody and the target, evaluated with the MM/PBSA method on an ensemble of configuration obtained by extensive MD sampling.

MM/PBSA is not a perfect benchmark, and its absolute values should not be interpreted as binding free energies or compared directly with experimental affinities. Its value lies in relative comparisons within a single system computed with an identical protocol. For series of structurally similar antibodies, the calculated energies have been shown to correlate with experimental affinities [32], and to separate good binders from poor ones. We therefore use the binding energy as a relative score, both to filter candidates and to compare the methods on this system, and not as a predictor of absolute affinity. The method comparison presented here is accordingly a comparison of the MM/PBSA scores that each method achieves. Finally, the calculation is independent of the scores used by the generative models themselves (sequence log-probabilities and structural confidence), and it therefore provides complementary information that can be used as an additional criterion in antibody design.

Relative to the wild type, ProteinMPNN matched the starting antibody on average, while the other methods were less favourable; a minority of designs, almost all from ProteinMPNN on bb3, exceeded it. When considering the average results, the best hit and the top 5 predictions, ProteinMPNN appears to be the best inverse-folding method. The other methods performed similarly on average, with AntiFold lowest on the best-candidate metrics. RFantibody showed a larger variance compared to the inverse folding models, but its top 5 predictions were second only to ProteinMPNN. The advantage of ProteinMPNN is not explained by its internal score. The properties of the sequences it samples (for example its preference for smaller and more positively charged residues, Table 2) may contribute. It is important to mention that these results are very specific to our setup and our system. Each method has been implemented using default or advised parameters, but it may be possible to fine tune them to improve the results.

A total of six antibodies appear to be significant improvements over the selected initial antibody, MG1131, which according to the original publication [35], has a very high binding affinity to the TIGIT protein (KD = 2.2 nM in Fab format; the bivalent IgG4 shows an avidity of 2.1 pM.). The six candidates, identified by a one-sided Welch t-test at p < 0.025, are ProteinMPNN M3, M20, M13, M12 and M9 on backbone bb3 and ProteinMPNN M18 on backbone bb1 (ΔΔG = −7.7 to −9.9 kcal/mol); their concentration in one method and one backbone, rather than the count itself, argues that they are not artefacts of the large number of tests; at the one-sided 5% level, AbMPNN adds one candidate (M12, bb3) and RFantibody two, while none of the AntiBMPNN or AntiFold candidates reaches significance. These improvements are predictions, and we cannot assert that the six candidates are truly better than MG1131: the predicted gains are smaller than the roughly 20 kcal/mol difference that translated into qualitative experimental differences in our previous tests [5]. Nevertheless, since these candidates are close variants of MG1131, the regime in which MM/PBSA scores track experiment best, we can reasonably expect that at least some of them are good binders. Experimental validation is ongoing and will be presented in a follow-up study.

Analysis of the models’ own scores illustrates the need for filtering based on binding energy. Each method scores its sequences according to its own plausibility criterion, but these scores do not predict the computed binding energy. The only sizeable correlation, for ProteinMPNN (pooled ρ = −0.65), has the opposite sign to that of a useful predictor and reflects differences between starting backbones; within each backbone no coefficient is significant. As a consequence, even the top-ranked candidates of each model span a very wide range of binding energies: about 26 kcal/mol between the best and the worst for the inverse-folding methods and 59 kcal/mol for RFantibody, well above the 20 kcal/mol difference that corresponded to a qualitative experimental difference in our previous tests [5], and large compared with the statistical uncertainty of the individual calculations. A model’s own ranking therefore cannot tell good candidates from poor ones, whereas the filter can: 30 of the 300 candidates (10%, 18 of them from ProteinMPNN) have ΔG ≤ −80 kcal/mol, more favourable than the wild type on any of the three backbones (−71.9 to −77.8 kcal/mol). These are the candidates most likely to bind well, and a filter that selects them cuts the number of designs to be tested by roughly an order of magnitude.

Finally, we observed that the choice of the initial configuration for the inverse-folding methods strongly affects the MM/PBSA score of the designed antibodies. Designs generated on the bb3 backbone, the least populated configuration of the wild-type trajectory (3 of 100 frames), consistently obtained more favourable scores than those from the other two backbones for all four models. Rarely visited configurations with favourable binding energies may therefore be valuable starting points for sequence redesign. This is a working hypothesis, based on a single frame per configuration, which we plan to explore with more focused simulations.

## CONCLUSIONS

Generative AI methods for protein design have become invaluable tools and could revolutionize drug discovery in the future. However, they still cannot be used in a complete closed loop without additional evaluation. Here we propose to use physics-based methods to predict binding affinities of newly designed antibodies to the target, in order to cover the “last mile” before expensive experiments. Our results motivate such filtering, given the large spread in computed binding energies among top-ranked candidates and the lack of a consistent correlation with the internal scores of the generative models. Furthermore they suggest that rarely visited configurations with favourable binding energy, which appear in molecular dynamics trajectories, may be useful starting points for sequence redesign.

## METHODS

### Test System and MD Protocol

The test system consists of the TIGIT-MG1131 antibody-antigen complex. The input PDB structure used in both design modes contains protein coordinates for the TIGIT antigen and the MG1131 antibody (PDB ID 7VYT) [35]. A few missing atoms are completed with MODELLER [38]. The structure is protonated with the default GROMACS pdb2gmx protocol, which assigns histidine protonation states automatically from the local environment [39]. Crystallographic waters are not included in the input structure and water is introduced during system solvation.

Three representative conformations are selected from the last equilibrated 30 ns of a single 100 ns NPT production trajectory of the complete complex and used as three distinct input backbones. One hundred frames are sampled uniformly from this segment and clustered by RMSD using the GROMOS algorithm implemented in GROMACS with a 0.15 nm cutoff. The clustering yields three clusters, and the middle structures of the clusters (90, 7, and 3 members) are taken as the backbones [5].

The MD system is solvated in a dodecahedral box with a minimum solute-to-box distance of 1.2 nm using the TIP3P water model. Potassium and chloride ions are added to neutralize the system and to achieve an ionic concentration of 0.15 M. Energy minimization is performed using the steepest-descent algorithm until the maximum atomic force is below 1000 kJ mol⁻¹ nm⁻¹. During minimization, position restraints of 1000 kJ mol⁻¹ nm⁻² are applied to all protein heavy atoms.

Equilibration is performed in two consecutive phases. The first phase consists of 1 ns of NVT equilibration with a 2fs integration time step and position restraints applied to protein heavy atoms. This is followed by 100 ps of NPT equilibration at a 2fs time step, with the restraints released. Ten independent 5 ns NPT production simulations are then performed, and each production trajectory is evaluated by MM/PBSA as described below.

All simulations are performed using GROMACS 2023 with the Amber99sb-ildn force field. All bond lengths are constrained using the LINCS algorithm. Long-range electrostatic interactions are calculated using the particle mesh Ewald (PME) method with a 1.0 nm real-space cutoff. Temperature is maintained at 310 K using the velocity-rescaling thermostat with a coupling constant of 1.0 ps, and pressure is maintained at 1 bar using the C-rescale barostat with a coupling constant of 2.0 ps. Coordinates are saved every 20 ps.

### Generative Sequence Design Protocols

#### ProteinMPNN

ProteinMPNN is a general inverse folding model that designs sequences for a fixed backbone with a message passing neural network, decoding residues in autoregressive order [12]. The pretrained model is used with a sampling temperature of 0.1, and Gaussian noise with a standard deviation of 0.5 Å is added to the backbone coordinates during design. For each of the three representative MD frames, 32,768 sequences are generated. Cysteine, glycine, and proline are excluded from sampling through a residue bias file, as in the original ANUBI platform [5]. Cysteine is excluded to reduce the possibility of non-native disulfide bond formation, whereas glycine and proline are excluded because of their effects on local backbone flexibility and conformational rigidity, respectively. The random seed is fixed at 37. Candidates are ranked by the model’s internal score (the mean negative log-likelihood of the designed positions), and the top 20 sequences per frame are retained for physics-based evaluation.

#### AbMPNN

AbMPNN keeps the ProteinMPNN architecture unchanged but fine-tunes its weights on antibody structures, including paired heavy and light variable regions and antibody-antigen complexes, which improves sequence recovery on the CDR loops [13]. The model is run with the abmpnn checkpoint and the settings of ProteinMPNN, namely a sampling temperature of 0.1, a backbone noise of 0.5 Å, and the exclusion of cysteine, glycine, and proline. The framework residues are fixed to the MG1131 sequence, and sampling is restricted to the CDR-H3 regions (Kabat numbering). The generated sequences are ranked by internal score (the mean negative log-likelihood of the designed positions), and the 20 highest scoring sequences per frame proceed to physics-based evaluation.

#### AntiBMPNN

AntiBMPNN is an inverse folding model specialized for antibody design, which conditions sequence sampling on the antibody-antigen interface. Sequence design is restricted to CDR-H3 region [14]. It is run with its antibody checkpoint (antibmpnn_020), a sampling temperature of 0.1, and the same exclusion of cysteine, glycine, and proline through a residue bias file. The backbone noise is lowered to 0.1 Å, because at 0.5 Å most residues of the CDR-H3 loop were redesigned in preliminary tests, 9 to 11 of the 12 residues at positions 99 to 110, which was considered too disruptive. The interface scoring mode is enabled, with interface residues defined as CDR residues of either the heavy or light chain whose Cα atom lies within 8 Å of any Cα atom of the TIGIT antigen in the corresponding input complex. Candidates are ranked by their occurrence frequency in the generated ensemble, and the top 20 sequences per frame are retained for physics-based evaluation.

#### AntiFold

AntiFold is an antibody design model built on the ESM-IF1 protein language model, which predicts residues from the structure with a transformer rather than the message passing architecture of the MPNN-based methods [15]. It is run on the same three representative complex conformations, with sequence design restricted to the CDR-H3 region (IMGT positions 107 to 117). A total of 32,768 sequences are sampled per frame at a temperature of 0.2. Because the original AntiFold code provides no option to restrict the sampled residues, the source code was modified to forbid mutations to cysteine, glycine, and proline. The random seed is fixed at 42. Candidates are ranked by the model’s internal score (the mean negative log-likelihood of the designed positions), and the top 20 sequences per frame are retained for physics-based evaluation.

#### RFantibody

The de novo design mode uses RFdiffusion in its RFantibody configuration to generate antibody backbones conditioned on the TIGIT antigen and the MG1131 antibody framework [10]. RFdiffusion is run for 50 diffusion steps without partial diffusion. The framework sequence and structural coordinates are fixed during diffusion, while the model generates CDR-loop conformations and samples the relative placement of the antibody with respect to the antigen.

The H3 loop is the primary design target, with its length sampled uniformly between 10 and 14 residues. The lengths of the H1, H2, L1, L2, and L3 loops are fixed to those of the MG1131 template. To guide backbone generation toward the known TIGIT-binding interface, hotspot residues were provided as conditioning information to RFdiffusion. These hotspots are the hTIGIT epitope residues reported for the MG1131-hTIGIT complex, with residue numbering converted to the structure used here: Gln32, Asn34, Glu36, Asp39, Leu42, Ile44, Asn46, Asp48, Leu49, His52, His87, Tyr89 and Thr93 [35]. A total of 100 antibody backbone designs is generated.

ProteinMPNN designs sequences for all six CDRs while keeping the framework and antigen sequences fixed. Five sequences are sampled per backbone at a temperature of 0.2, corresponding to 500 candidate backbone-sequence pairs. No additional backbone noise is applied during sequence design, and cysteine and the unknown-residue symbol X are excluded from sampling by default.

### Structure Prediction and Filtering

For the de novo mode, each candidate backbone-sequence pair generated by the RFantibody pipeline described above is subjected to structure prediction with RoseTTAFold2, using its pretrained weights without modification, 10 recycling iterations, and a hotspot visibility proportion of 0.1. No random seed is explicitly set [40]. The predicted structure is compared with the corresponding RFdiffusion-generated backbone, and two filtering criteria are applied sequentially.

First, candidates with a predicted aligned error (pAE) greater than 10 are excluded. The remaining candidates are ranked in ascending order of the target-aligned antibody RMSD reported by RoseTTAFold2, and the top 60 are retained for the physics-based evaluation. This cutoff was selected to balance the number of candidates retained for downstream evaluation with the associated computational cost.

This structure prediction and filtering procedure is applied only in the de novo mode since the input structures from the backbone-fixed mode are complex conformations sampled from an existing MD trajectory, for which an additional structure prediction step is not required. Instead, the 20 highest scoring sequences per backbone are retained as described above. For each retained candidate, all positions where the designed sequence differs from the input frame are substituted with MODELLER, following the standard MODELLER mutation protocol. For each substitution, the mutated sidechain is rebuilt from internal coordinates and optimized while the rest of the structure is held fixed, with the immediately neighbouring non-bonded atoms included in a second optimization pass. The optimization combines conjugate gradients (up to 200 iterations per stage) and a short molecular dynamic annealing protocol with a 4 fs time step, in which the temperature is ramped from 150 to 1000 K and back to 300 K in 200 iterations per stage, and ends with a final conjugate gradient refinement. Stereochemical, backbone phi/psi, and chi1 to chi4 sidechain dihedral restraints are taken from the MODELLER libraries [38].

### MM/PBSA Binding Free Energy

All candidates retained from the generative design and structure filtering procedures are evaluated with the ANUBI platform. For each candidate, ANUBI prepares the simulation system by solvating the complex in TIP3P water with a 1.0 nm solute-to-box margin, adding K⁺ and Cl⁻ ions to 0.15 M, and generating the topology and coordinate files with gmx pdb2gmx and the Amber99sb-ildn force field [5].

The system is equilibrated with the minimization and equilibration protocol described above, followed by ten independent 5 ns NPT production simulations. Each replica is equilibrated with a fresh random velocity seed (gen_seed = −1 in the NVT step), and the production run continues from the equilibrated state without regenerating velocities (gen-vel = no).

Binding free energies are calculated with gmx_MMPBSA in single-trajectory mode, in which the receptor, ligand, and complex configurations are all extracted from the same production trajectories, avoiding separate simulations of the unbound species. The binding free energy is evaluated per frame as [41]:

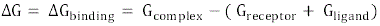

where each term combines the molecular mechanics energy of the force field with an implicit solvent contribution. The polar part of the solvation free energy is obtained by solving the linearized Poisson-Boltzmann equation with a solute dielectric constant of 1, a solvent dielectric constant of 80, and an ionic strength of 0.15 M. The nonpolar part is estimated from the solvent-accessible surface area with the LCPO model. Configurational entropy is not included, following the protocol of the original ANUBI implementation [5]. Only the final 150 frames of each production trajectory, corresponding to the last 3 ns of each replica, enter the calculation. For each candidate, the final *ΔG* is reported as the arithmetic mean of the ten replica estimates, with the standard deviation describing the variability across replicas. The effect of each designed sequence relative to the wild type is reported as

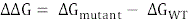

where the *ΔG*_WT_ is the reference value obtained by applying the same protocol (ten replica MD and MM/PBSA), and negative values indicate stronger binding.

The two computational stages are overlapped: the MM/PBSA evaluation of a completed replica runs on the CPU while the next production replica runs on the GPU, so that the molecular dynamics and MM/PBSA stages proceed in parallel, following the execution strategy of the original ANUBI implementation.

### Sequence Analysis

RFantibody sequences are divided into their six CDRs using the framework-anchor patterns of the design models, whereas the four backbone-fixed models redesign only the CDR-H3 (fixed length). Each CDR is aligned to its wild-type counterpart by global sequence alignment. Substitution counts and per-position statistics are computed over the wild-type-aligned positions only: positions at which a candidate carries a deletion are excluded from the denominators, and inserted residues beyond the wild-type columns are not counted as substitutions. CDR-length variability is reported per CDR for RFantibody, whose diffusion model is free to change the loop length, among its six CDRs only the CDR-H3 length varies (10-14 residues).

The character of the introduced substitutions is described by the mean BLOSUM62 score per substituted position [36], the mean change in charge (Δcharge; R/K +1, D/E −1, H 0), the mean change in residue volume (Δvolume, Å³) and the mean change in hydropathy (Δhydropathy) per substituted position, together with the net charge of the redesigned CDRs computed over the complete designed sequences. For the four backbone-fixed models, which redesign only CDR-H3, these metrics are evaluated over the 12 CDR-H3 positions of the 20 retained candidates per model and backbone (n = 60 per model); the net charge is that of the redesigned CDR-H3. For RFantibody, which redesigns all six CDRs, the metrics are pooled over all six CDRs of the 60 retained candidates (2,267 substituted positions). Substitutions are counted only at wild-type-aligned positions, with deletions excluded and insertion residues beyond the wild-type length not counted.

The per-position amino-acid composition of a set of sequences is summarized with its Shannon entropy (bits), and the 95% confidence interval of the entropy of the retained designs is estimated by bootstrap (2,000 resamples). For the backbone-fixed models, mean entropy values are reported over the 12 CDR-H3 positions for the full design pool, for the retained top-20 sequences counted once each, and for the same 20 sequences re-weighted by their sampling frequency in the pool; the three values separate the diversity of the sampler from the diversity removed by the selection. The dependence of the retained designs on the input backbone is quantified by the generalized Jensen–Shannon divergence (GJSD) of the three per-frame profiles, computed as the entropy of the mixture of the three backbone profiles minus their mean entropy, averaged over the 12 CDR-H3 positions. For RFantibody, per-position entropies are reported separately for each of the six CDRs. The GJSD does not apply to the de novo mode, which has no per-frame grouping.

The diversity of the design pools is reported as the number of unique sequences per full pool and as the mean pairwise Hamming distance of the retained sets. For RFantibody, which redesigns all six CDRs, the pairwise Levenshtein distance between the complete six-CDR sets (1,770 pairs) is used instead. A sequence-mutation tree connecting the wild type together with all 240 retained backbone-fixed candidates and the 60 RFantibody candidates was rendered with the ggtree package (Supplementary Figure 1). All sequences are represented in a common coordinate system, given by their CDR-H3 edits relative to the wild-type sequence (RSGSGWFGALDY). The four backbone-fixed models, which redesign CDR-H3 by substitution only, are represented by their substitutions alone. For RFantibody, whose CDR-H3 loops have variable length (10–14 residues), the CDR-H3 was extracted with the conserved Cys+3-to-WG anchor and aligned to the 12 wild-type positions by dynamic programming, and substitutions, deletions, and insertions were represented as distinct edit states. Each branch corresponds to one edit, so candidates sharing the same edits share the same branches.

### Statistical Analysis

For each candidate, the reported binding free energy ΔG is the arithmetic mean of the ten per-replica estimates, with the standard deviation *σ*_ΔG_ computed across the ten replicas, which are initialized with distinct random velocity seeds and treated as independent samples. These replicas differ only in their initial velocities and are launched from the same equilibrated structure, so they sample a single basin. Their spread therefore measures the noise of the MM/PBSA estimate rather than the full uncertainty in the binding free energy, which it is likely to underestimate.

The five methods are compared with two-sided Welch t-tests on the per-candidate ΔG values (n = 60 per method, Welch-Satterthwaite degrees of freedom; Table 4, Figure 6C). The uncertainty of the Top-5 mean ΔG of each method is estimated by bootstrap: 10,000 resamples are drawn over the candidate pools with a fixed seed (42), the Top-5 mean is recomputed for each resample, and 95% confidence intervals are taken as the 2.5th and 97.5th percentiles of the bootstrap distribution. For Top-5 mean differences between methods, the same resample indices are applied to both pools (Figure 7).

The dependence of design quality on the input backbone is assessed by pooling the candidates of the four backbone-fixed models per backbone (n = 80) and comparing the three groups with two-sided Welch t-tests for the three pairwise comparisons (Table 5), with Bonferroni correction for the three comparisons. We also visualizes this comparison (Figure 9B): per-candidate binding free energies grouped by input backbone, with the per-frame wild-type references shown as dotted lines.

To decide whether a designed antibody binds better than the wild type, each candidate is compared with the wild-type reference evaluated on the same backbone by a one-sided two-sample Welch t-test on the ten per-replica binding free energies, with Welch-Satterthwaite degrees of freedom (9 to 18). A candidate is counted as significantly better when its one-sided p value falls below 0.05 or 0.025, the latter equivalent to p < 0.05 two-sided (Table 7). The wild-type references of the three backbones are obtained with the same ten-replica protocol.

The agreement between the internal evaluation metrics of the models (log-probabilities, occurrence frequency, pAE, target-aligned RMSD) and the MM/PBSA estimates is quantified with the Spearman rank correlation coefficient (Figure 8).

### Computational resources

All calculations were performed on the institutional high performance computing cluster at Xi’an Jiaotong-Liverpool University, on GPU nodes equipped with NVIDIA GeForce RTX 4090 graphics cards. ProteinMPNN, AbMPNN, AntiBMPNN, AntiFold, RFdiffusion, and RoseTTAFold2 inference all ran on these GPU nodes. The physics evaluation performed by ANUBI, which covers the GROMACS molecular dynamics simulations and the MM/PBSA calculations, made use of both the GPU and CPU resources.

The physics evaluation of one candidate, common to both modes, comprises one NVT equilibration, ten independent 5 ns NPT simulations, and ten MM/PBSA calculations. A single GPU node completes roughly 20 such evaluations in about five days, depending on system size. The 240 backbone-fixed evaluations and the 60 de novo candidates therefore correspond to approximately 75 node days in total. Distributed across eight GPUs in parallel, the complete benchmark finishes within about 10 days. Most of the cost arises from the physics evaluation performed by ANUBI, whereas backbone generation, sequence design, and structure validation account for a smaller fraction [5].

## AKNOWLEDGMENT

This work was supported by Xi’an Jiaotong-Liverpool University: Research Development Fund RDF-23-01-026 to FZ, Post Graduate Research Project Scholarship FOSA2406006 to WW and FZ. We thank Prof. Michael Levitt, Stanford University, for the precious comments and suggestions on our work. DB gratefully acknowledge the funding support by the Joint Research Project of the Alliance of Guangzhou International Sister-City University (GISU). Simulations were carried out on the XJTLU HPC cluster.

## SUPPLEMENTARY FIGURES

**Supplementary Figure 1.**
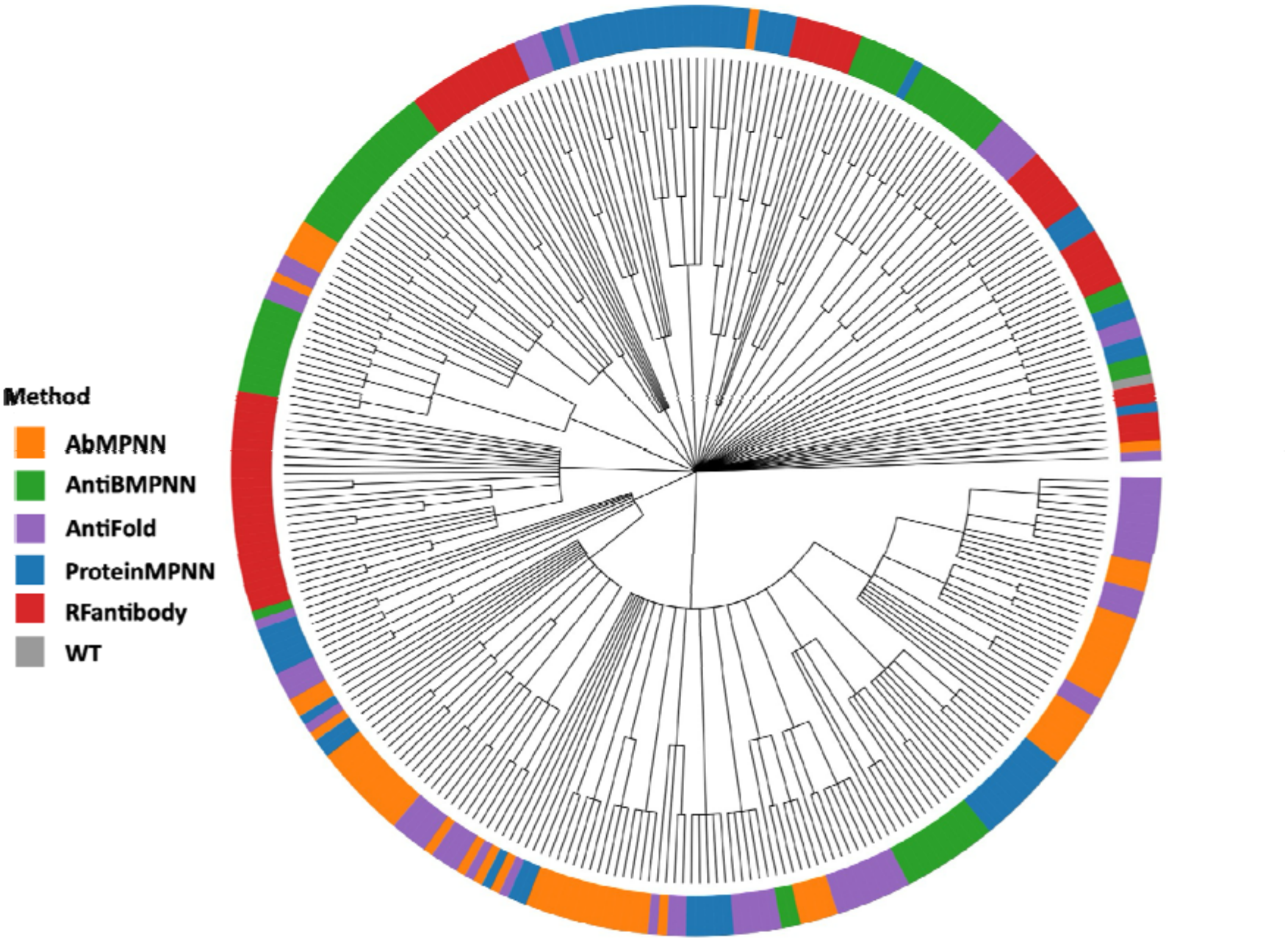
Mutation tree of the retained candidate sequences. A single tree connects the wild type together with all 240 retained candidates of the four backbone-fixed models (60 per model) and the 60 RFantibody candidates. All sequences are represented in a common coordinate system, given by their CDR-H3 edits relative to the wild-type sequence (RSGSGWFGALDY): substitutions for the four backbone-fixed models, and substitutions together with deletions and insertions for RFantibody, whose CDR-H3 loops have variable length. Branches are drawn in black, the leaves are arranged in a circle and colored by design method (ProteinMPNN, AbMPNN, AntiBMPNN, AntiFold, RFantibody, wild type in gray).

**Supplementary Figure 2.**
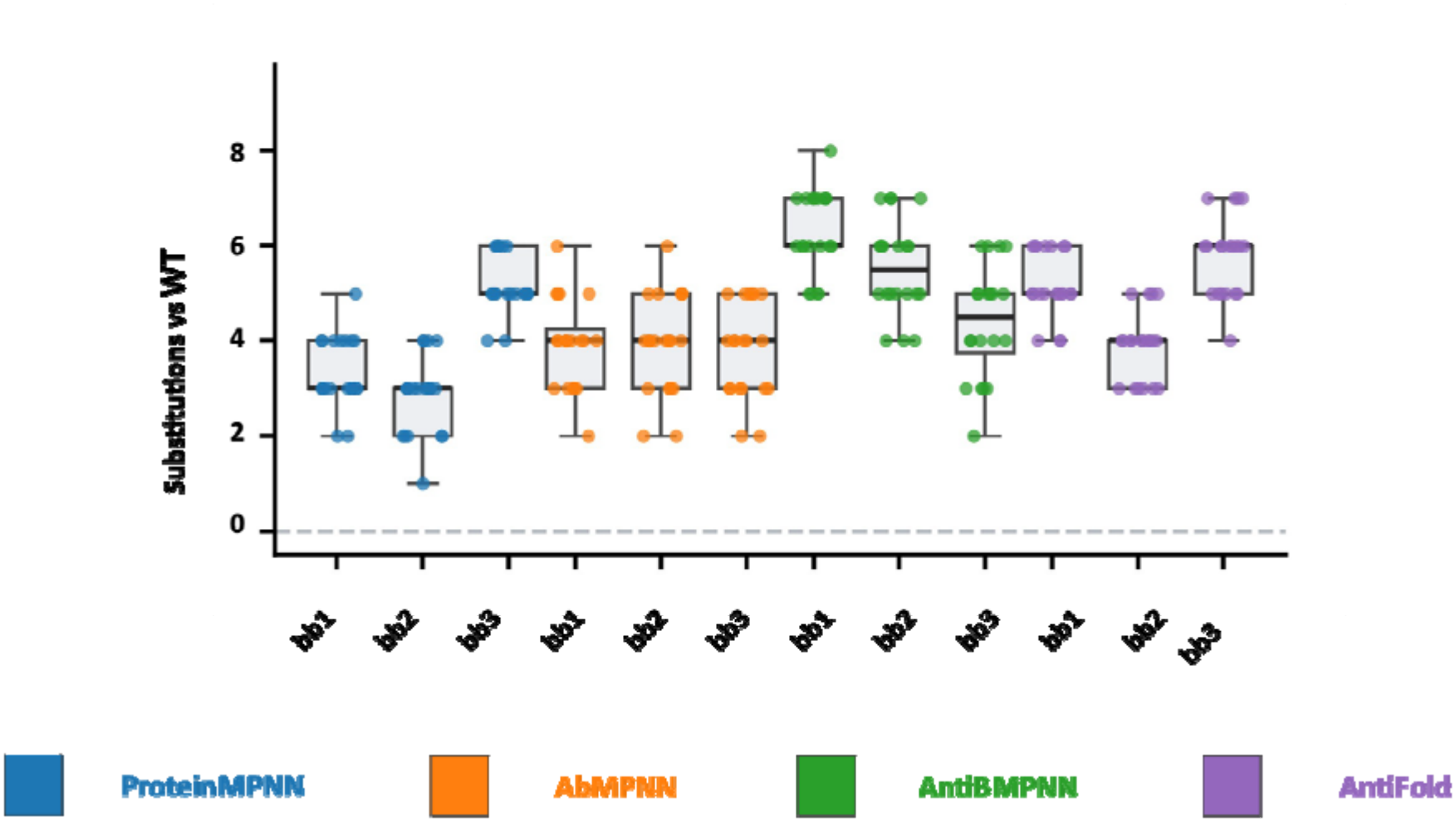
Number of substitutions per candidate relative to the wild type, shown for each model and input backbone (n = 20 per backbone). The boxes show the median and quartiles, the dots mark individual candidates, and the maximum number of substitutions per model is annotated above each block.

## SUPPLEMENTARY TABLES

**Supplementary Table 1.** Internal scores, ΔΔG correlations, and mean ΔG per input backbone. Spearman correlations between internal scores and ΔΔG, pooled and within each input backbone (n = 20 per backbone). Values in parentheses are two-sided p values.

| **Method (score)** | **Pooled (n=60)** | **bb1** | **bb2** | **bb3** |
|---|---|---|---|---|
| **ProteinMPNN** | -0.65 (2x10<sup>-8</sup>) | -0.27 (0.25) | +0.42 (0.06) | -0.13 (0.58) |
| **AbMPNN** | -0.27 (0.03) | -0.08 (0.75) | -0.19 (0.43) | +0.24 (0.30) |
| **AntiBMPNN** | +0.28 (0.03) | -0.18 (0.45) | +0.05 (0.84) | -0.14 (0.56) |
| **AntiFold** | +0.15 (0.25) | +0.19 (0.42) | +0.12 (0.60) | -0.07 (0.77) |
| **Method** | **bb1** | **bb2** | **bb3** |  |
| **ProteinMPNN** | -73.9 | -68.4 | -82.5 |  |
| **AbMPNN** | -66.2 | -65.2 | -76.2 |  |
| **AntiBMPNN** | -66.9 | -64.1 | -75.2 |  |
| **AntiFold** | -65.4 | -67.6 | -72.5 |  |

## REFERENCES

[1] G. Winter, Harnessing Evolution to Make Medicines (Nobel Lecture)†, Angewandte Chemie International Edition 58, 14438 (2019).

[2] R. A. Lerner, Combinatorial antibody libraries: new advances, new immunological insights, Nat Rev Immunol 16, 498 (2016).

[3] M. A. Soler, B. Medagli, M. S. Semrau, P. Storici, G. Bajc, A. de Marco, A. Laio, and S. Fortuna, A consensus protocol for the in silico optimisation of antibody fragments, Chem Commun (Camb) 55, 14043 (2019).

[4] D. Buratto, Y. Wan, X. Shi, G. Yang, and F. Zonta, In Silico Maturation of a Nanomolar Antibody against the Human CXCR2, Biomolecules 12, 1285 (2022).

[5] D. Buratto, W. Wang, X. Zhang, Q. Zhu, J. Meng, D. J. Rigden, R. Zhou, and F. Zonta, ANUBI: A Platform for Affinity Optimization of Proteins and Peptides in Drug Design, J Chem Theory Comput 22, 696 (2026).

[6] E. Callaway, “It will change everything”: DeepMind’s AI makes gigantic leap in solving protein structures, Nature 588, 203 (2020).

[7] J. Jumper et al., Highly accurate protein structure prediction with AlphaFold, Nature 596, 583 (2021).

[8] J. Abramson et al., Accurate structure prediction of biomolecular interactions with AlphaFold 3, Nature 630, 493 (2024).

[9] J. L. Watson et al., De novo design of protein structure and function with RFdiffusion, Nature 620, 1089 (2023).

[10] N. R. Bennett et al., Atomically accurate de novo design of antibodies with RFdiffusion, Nature 649, 183 (2026).

[11] A. Marshall, AI turbocharges antibody hunt for binders with drug-like qualities, Nature Biotechnology 44, 334 (2026).

[12] J. Dauparas et al., Robust deep learning-based protein sequence design using ProteinMPNN, Science 378, 49 (2022).

[13] F. A. Dreyer, D. Cutting, C. Schneider, H. Kenlay, and C. M. Deane, Inverse folding for antibody sequence design using deep learning, arXiv (2023).

[14] Z.-Y. Sun et al., AntiBMPNN: Structure-Guided Graph Neural Networks for Precision Antibody Engineering, Adv Sci (Weinh) 12, e04278 (2025).

[15] M. H. Høie, A. M. Hummer, T. H. Olsen, B. Aguilar-Sanjuan, M. Nielsen, and C. M. Deane, AntiFold: improved structure-based antibody design using inverse folding, Bioinformatics Advances 5, vbae202 (2025).

[16] K. H. Han, Y.-C. Li, R. Parveen, S. Venkataraman, and C.-W. Lin, Technologies for Monoclonal Antibody Discovery and Development, Int J Mol Sci 26, 10470 (2025).

[17] L. F. Vecchietti, B. N. Wijaya, A. Armanuly, B. Hangeldiyev, H. Jung, S. Lee, M. Cha, and H. M. Kim, Artificial intelligence-driven computational methods for antibody design and optimization, MAbs 17, 2528902 (2025).

[18] J. Li, M. A. Ige, C. Zhang, L. Liao, F. Rasul, X. Ren, X. Wan, Y. Chen, and H. Zhang, A bio-inspired computational pipeline for antibody screening and repurposing, Brief Bioinform 27, bbag183 (2026).

[19] S. Passaro, et al., Boltz-2: Towards Accurate and Efficient Binding Affinity Prediction, bioRxiv (2025).

[20] C. D. Team, et al., Zero-shot antibody design in a 24-well plate, bioRxiv (2025).

[21] N. Corley, et al., Biomolecular design through latent reasoning with RFD4-Proteina, bioRxiv (2026).

[22] T. Uçar, C. Malherbe, and F. Gonzalez, Benchmarking Generative Models for Antibody Design & Exploring Log-Likelihood for Sequence Ranking, bioRxiv (2024).

[23] H. Yang, Z. Xiong, and F. Zonta, Construction of a Deep Neural Network Energy Function for Protein Physics, J. Chem. Theory Comput. 18, 5649 (2022).

[24] F. Noé, S. Olsson, J. Köhler, and H. Wu, Boltzmann generators: Sampling equilibrium states of many-body systems with deep learning, Science 365, eaaw1147 (2019).

[25] C. Malbranke, D. Bikard, S. Cocco, R. Monasson, and J. Tubiana, Machine learning for evolutionary-based and physics-inspired protein design: Current and future synergies, Curr Opin Struct Biol 80, 102571 (2023).

[26] H. Xu, R. Mi, G. Bai, Y. Kang, C. Sun, Y. Wang, C. Chen, and B. Ma, Catching enhanced flexibility in antibody-antigen recognition: critical evaluation of physics-based and AI-driven methods, MAbs 18, 2743404 (2026).

[27] M. Baek et al., Accurate prediction of protein structures and interactions using a three-track neural network, Science 373, 871 (2021).

[28] S. Genheden and U. Ryde, The MM/PBSA and MM/GBSA methods to estimate ligand-binding affinities, Expert Opin Drug Discov 10, 449 (2015).

[29] T. R. Gonzalez, K. P. Martin, J. E. Barnes, J. S. Patel, and F. M. Ytreberg, Assessment of software methods for estimating protein-protein relative binding affinities, PLOS ONE 15, e0240573 (2020).

[30] C. Wang, D. Greene, L. Xiao, R. Qi, and R. Luo, Recent Developments and Applications of the MMPBSA Method, Front. Mol. Biosci. 4, (2018).

[31] E. Wang, H. Sun, J. Wang, Z. Wang, H. Liu, J. Z. H. Zhang, and T. Hou, End-Point Binding Free Energy Calculation with MM/PBSA and MM/GBSA: Strategies and Applications in Drug Design, Chem. Rev. 119, 9478 (2019).

[32] I. Autiero, D. Buratto, F. Guo, W. Wang, M. R. Biswal, K. C. Chan, R. Zhou, and F. Zonta, Assessing Computational Strategies for the Evaluation of Antibody Binding Affinities, Journal of Chemical Theory and Computation 21, 11271 (2025).

[33] R. F. Alford et al., The Rosetta All-Atom Energy Function for Macromolecular Modeling and Design, J Chem Theory Comput 13, 3031 (2017).

[34] H. Harjunpää and C. Guillerey, TIGIT as an emerging immune checkpoint, Clin Exp Immunol 200, 108 (2020).

[35] B.-S. Jeong et al., Structural and functional characterization of a monoclonal antibody blocking TIGIT, MAbs 14, 2013750 (2022).

[36] S. Henikoff and J. G. Henikoff, Amino acid substitution matrices from protein blocks., Proc Natl Acad Sci U S A 89, 10915 (1992).

[37] R. Angioni, et al., RAGE engagement by SARS-CoV-2 enables monocyte infection and underlies COVID-19 severity, CR Med 4, (2023).

[38] B. Webb and A. Sali, Comparative Protein Structure Modeling Using MODELLER, Curr Protoc Bioinformatics 54, 5.6.1 (2016).

[39] M. J. Abraham, T. Murtola, R. Schulz, S. Páll, J. C. Smith, B. Hess, and E. Lindahl, GROMACS: High performance molecular simulations through multi-level parallelism from laptops to supercomputers, SoftwareX 1-2, 19 (2015).

[40] M. Baek, I. Anishchenko, I. R. Humphreys, Q. Cong, D. Baker, and F. DiMaio, Efficient and accurate prediction of protein structure using RoseTTAFold2, bioRxiv (2023).

[41] P. A. Kollman et al., Calculating structures and free energies of complex molecules: combining molecular mechanics and continuum models, Acc Chem Res 33, 889 (2000).

